# A Multiparametric Approach Using a Human Liver Chip for the Early Prediction of Drug-Induced Liver Injury

**DOI:** 10.64898/2026.12.23.776414

**Authors:** Ji Hye Seo, Gauri Kulkarni, Mathew B. Albaum-Getzen, Jake T. Chaff, Yu-Chieh Yuan, Xiaohua Qian, Haiqing Bai, Sen Ye, Xin Xie

**Affiliations:** Xellar Biosystems, Boston, MA, US; Shanghai Yaosu Keji Co., Ltd., Shanghai 201400, China; Henan Academy of Innovations in Medical Science, Zhengzhou, Henan 450000, China

**Keywords:** Microphysiological systems (MPS) · New approach methodologies (NAMs) · Drug-Induced Liver-Injury (DILI) · Context of use (CoU)

## Abstract

Accurate preclinical safety assessment is critical for drug development, yet traditional in vitro and animal models often fail to replicate the complexity of human liver physiology, leading to limited predictive accuracy. To address this gap, advanced microphysiological systems (MPS), including Liver-Chip platforms, have been developed to provide more physiologically relevant environments for drug toxicity testing. In this study, we present an optimized primary human hepatocyte-based 3D Liver-Chip platform leveraging Xellar’s proprietary microfluidic devices to improve the assessment of drug-induced liver injury (DILI). Our initial proof-of-concept study demonstrated high cell viability, stable ALB production, and robust hepatocyte functionality. To further validate the platform’s reproducibility, we evaluated hepatocyte performance across three independent human hepatocyte donors, confirming consistent viability, sustained ALB secretion, minimal alanine transaminase (ALT) release, and reproducible hepatotoxicant responses. Additionally, we explored the effects of dynamic media perfusion using a rocker-based gravity-driven culture system to better replicate human physiological conditions. Two well-characterized hepatotoxicants, acetaminophen (APAP) and troglitazone (TGZ), both classified as compounds of Most-DILI-concern in the FDA DILIrank 2.0 database^1,2^, were tested under both static and dynamic conditions.

Functional readouts including ALB secretion, ALT release, and live/dead cell imaging showed that the dynamic culture significantly increased sensitivity to hepatotoxicant-induced toxicity compared to static conditions. These findings demonstrate the robustness and versatility of Xellar’s liver-chip platform for predictive toxicology applications. By modelling reproducibility and/or variability across multiple donors and improved hepatotoxicity detection under dynamic fluid flow conditions, this model provides a highly physiologically relevant tool for preclinical drug safety assessments. Due to the risk of DILI, liver enzymes such as ALT are closely monitored in patients during clinical trials. When liver enzymes are elevated, additional tests are needed to understand whether the drug is causing liver injury and to identify the possible mechanisms. Combining clinical data with results from appropriate mechanistic assays can provide a more complete assessment of the potential liver injury risk. This weight-of-evidence approach helps determine whether an investigational drug may pose a risk of severe DILI and whether it is safe to continue clinical development. Therefore, using the most responsive PHH donor selected from three evaluated donors, we assessed additional multiple functional and mechanistic endpoints in our Liver-Chip model using compounds with moderate to high DILI risk. These endpoints included CYP3A4 activity, ATP levels, MitoTracker, TMRM, Cell Painting, and RNA-seq analysis. Together, these complementary assays will provide a broader assessment of DILI and its potential mechanisms in the Liver-Chip model.

## Introduction

DILI remains a major challenge in drug development, as its multifactorial mechanisms, human-specific factors, and high development costs are difficult to recapitulate in traditional preclinical models.^3–7^ DILI can arise through diverse cellular and molecular processes, and current preclinical approaches do not fully predict human hepatotoxicity.^3,4^ Primary human hepatocytes (PHH)s remain an important model for studying human liver biology and drug-induced toxicity, but their phenotype and function can be difficult to maintain under conventional culture conditions.^8,9^ Advanced three-dimensional and microphysiological systems (MPS) can provide more physiologically relevant microenvironments that support the maintenance of hepatic functions.^9–12^

The increasing adoption of new approach methodologies (NAMs) reflects a broader shift toward human-relevant approaches for drug safety assessment and reducing reliance on animal testing.^4,13^ Organ-on-a-chip and other MPS are particularly promising because they incorporate human-derived cells within tissue-specific microenvironments and physiological cues, providing opportunities to model human organ function and drug responses *in vitro*.^10–12^ This regulatory landscape has also evolved, including enactment of the FDA Modernization Act 2.0 and the FDA’s 2026 draft guidance on the use of NAMs in drug development. ^1,14,15^ The FDA guidance provides recommendations for the scientific characterization and validation of NAMs, including consideration of the Context of Use (CoU), Human Biological Relevance, Technical Characterization, and whether a NAM is Fit-for-Purpose for its intended application.^15^

Biological variability among PHH donors is another important consideration for human-relevant liver models. Substantial interindividual differences in hepatic responses have been observed across human hepatocyte donors, and studies using large donor panels indicate that small donor panels may underestimate the range of human biological variability.^16–18^ Therefore, evaluation across multiple donors can provide important information about the robustness and biological range of a Liver-Chip model. In addition, quantitative and standardized characterization of MPS is important for assessing reproducibility and defining their intended applications.^19–22^

Because DILI involves multiple biological processes, complementary functional, cellular, and molecular endpoints may provide a more informative assessment than a single cytotoxicity measurement.^3,4^ Understanding target biology and drug mechanism-of-action (MOA) within a disease-relevant context is becoming realized with new advances in human cell-based phenotypic assay technologies integrated with advances in molecular biology, genomics, proteomics, and computational biology to advance the fields of network pharmacology and emerging phenomics’ drug discovery. ^23,24,25,26,27^ High-content phenotypic profiling can capture cellular changes across multiple morphological features, while transcriptomic analysis can provide complementary information on gene-expression programs and biological pathways. Recent work in PHHs demonstrated that Cell Painting could detect compound-induced bioactivity at lower concentrations than conventional cytotoxicity assays and provide information relevant to compound mode of action. ^28^

In this study, we developed and characterized a primary human hepatocyte Liver-Chip model for DILI assessment using multiple PHH donors and static and dynamic culture conditions. We evaluated complementary functional and cellular endpoints, including ALB production, ALT release, cell viability, mitochondrial membrane potential, mitochondrial expression, and ATP levels with most DILI concern compounds. Previous studies have demonstrated the utility of Liver-Chip platforms for evaluating hepatic function and drug-induced hepatotoxicity using complementary biochemical and cellular endpoints. ^29–31^ We further incorporated Cell Painting and transcriptomic analyses to increase the phenotypic and mechanistic resolution of drug-induced responses.^28,32^ Together, these approaches provide a multidimensional framework for characterizing Liver-Chip responses and evaluating its potential for a defined, fit-for-purpose DILI application.

## Results

### Functional characterization of the Liver-Chip model

The OC-Plex^TM^ 8/32 is an injection-molded microfluidic platform developed for scalable drug testing across different throughput levels and perfusion configurations.^31,33^ They support either static or gravity-driven, bidirectional oscillatory flow. Each OC-Plex^TM^ 32 device consists of four independent OC-Plex^TM^ 8 units assembled within a carrier, which also serves as an imaging adaptor. Each OC-Plex^TM^ 8 device contains eight independent chips, each featuring two channels: a gel channel for hydrogel and cell seeding, and a medium channel for medium perfusion, vascularization, or immune cell introduction.^33^ A total of 5,000 PHHs were embedded in the 3D hydrogel and seeded in the gel channel, with culture medium in the perfusion channel of each chip on Day 0. Flow was initiated on Day 1 under either static or gravity-driven flow conditions, and a serum-free culture medium was introduced on Day 2. PHH morphology and viability during on-chip culture were confirmed as previously described.^31^ ALB and urea production were evaluated from Days 7 to 14 to assess hepatocyte function.

Beginning on Day 7, ALB production exceeded the IQ-MPS (International Consortium for Innovation and Quality in Pharmaceutical Development–Microphysiological Systems) guidance threshold of 37 µg/million cells/day^34^ across all three PHH donors and was maintained throughout the 14-day culture period under both static (**Figure 1C**) and dynamic (**Figure 1D**) conditions. Likewise, urea production remained stable and exceeded the IQ MPS guidance threshold of 57 µg/million cells/day^34^ under both culture conditions throughout the 14-day culture period (**Figure 1E**).

**Figure 1:**
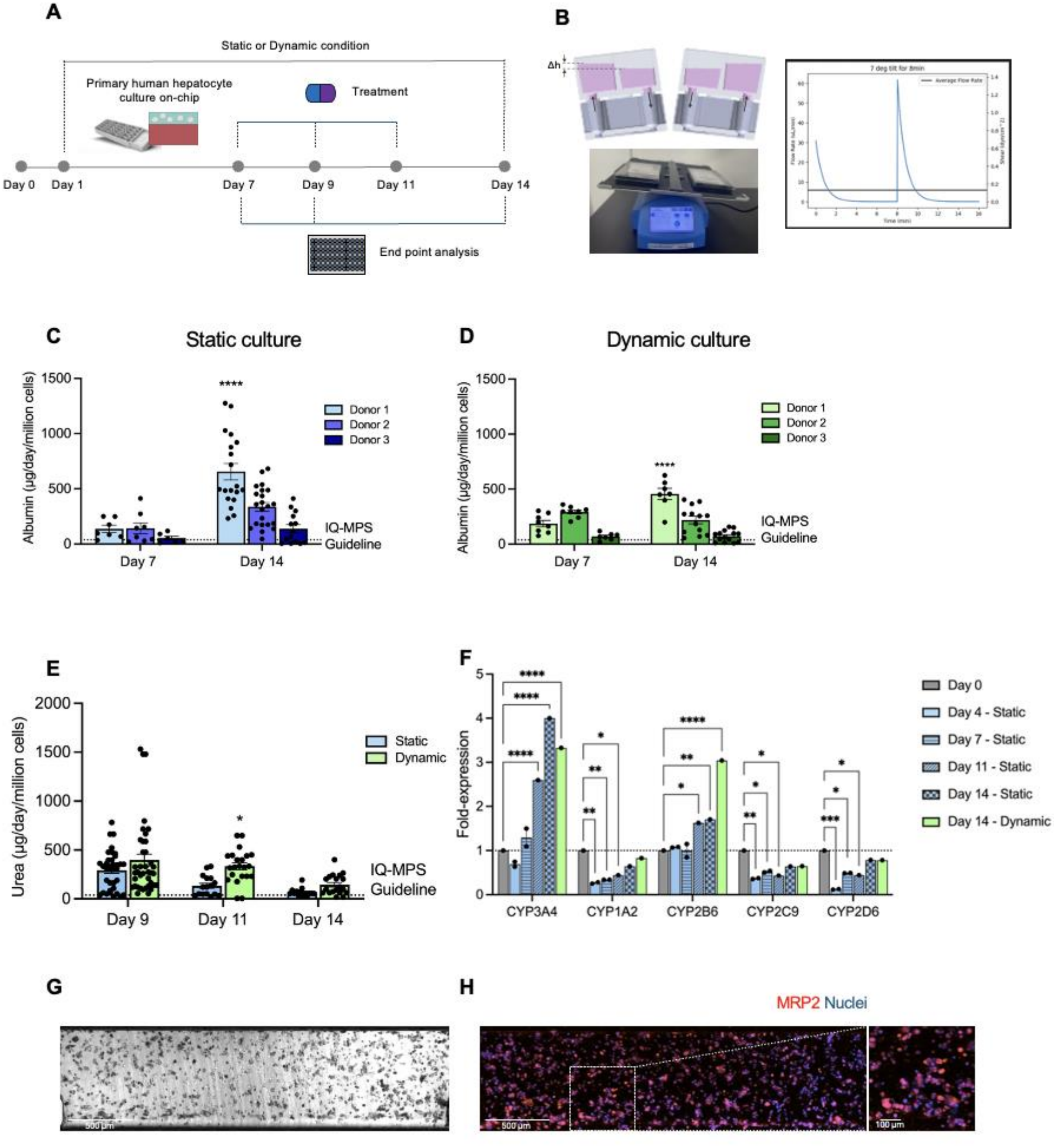
Characterization of 3 PHH donors on the Liver Chip under static and dynamic conditions. **A)** Timeline from Day 0, PHH seeding, through Day 14, study termination. Drug treatment began on Day 7 with medium exchanged on Days 9 and 11. Devices remained static or were moved to a **B)** rocker on Day 1 to initiate gravity-driven perfusion. Devices rocked at a ±7° tilt which was held for 8 min. This cycle was repeated until Day 14. Albumin secretion was measured from donors 1-3 on Days 7 and 14 post-seeding under **C)** static or **D)** dynamic conditions. Donor 1 demonstrated an increase in albumin production over the 7 days, regardless of flow condition. Donors 2-3 maintained albumin secretion through days 7-14. **E)** Urea production from PHH donor 1 was measured on Days 9, 11, and 14 post-seeding under static or dynamic flow conditions. A significant increase in urea production was observed under dynamic flow as compared to static culture. **F)** The expression of CYP450 enzymes was measured on Days 4, 7, 11, and 14 post-seeding under static condition, and Day 14 post-seeding under dynamic flow conditions. All samples are compared to freshly thawed PHH (Day 0). **G)** Brightfield imaging and **H)** MRP2 expression of PHH from Day 14 under dynamic flow conditions demonstrate healthy PHH morphology and MRP2 expression. Statistics: Two-way ANOVA, Dunnet’s test, Mean±SEM, *p<0.05, **p<0.005, ***p<0.0005, ****p<0.0001.

Oxidation, reduction, and hydrolysis are the main drug metabolism pathways before excretion. ^35^ The most abundant enzyme family of phase I metabolism is the cytochrome P-450 (CYP) system, a microsomal superfamily of isozymes that catalyze the oxidation of the many drugs. ^36,37^ Quantitative PCR analysis of cytochrome P450 (CYP) genes demonstrated a two- to four-fold increase in the most abundant isoform, CYP3A4, expression on Day 14 compared with freshly thawed PHHs (**Figure 1F**). A time-dependent increase was observed, as expression was highest on Day 14. Both static and dynamic culture showed a similar increase as compared to the control, suggesting either culture condition supports a high metabolic competency. As the predominant hepatic CYP enzyme responsible for the metabolism of approximately 50% of clinically used drugs, increased CYP3A4 expression indicates improved hepatic metabolic function. ^38,39^ Additionally, CYP2B6 demonstrated a time-dependent increase in expression, with the maximum expression observed on Day 14 under dynamic conditions. CYP2B6 has been demonstrated to play a role in the metabolism of 2%-10% of clinically used drugs.^40^ The other isoforms tested (CYP1A2, CYP2C9, CYP2D6) showed no significant changes by Day 14 as compared to the Day 0 sample, suggesting their expression is maintained on the chips. Representative bright-field images of hepatocytes (**Figure 1G**) and fluorescence microscopy images acquired using the Agilent BioTek Lionheart LX automated microscope confirmed liver-specific morphological structure as indicated by the presence of key drug transporters, such as multidrug resistance-associated protein-2 (MRP-2) (**Figure 1H**), alongside with a representative brightfield image (**Figure 1G**). MRP-2 is found on the canalicular membrane of PHH, denoting the presence of bile canaliculi formation and proper polarization of the cells.^2^ Collectively, these findings demonstrate that PHHs cultured on the human Liver-Chip maintain key hepatocyte form and functionality over 14 days which supports the platform’s suitability for in vitro DILI assessment.

### Donor-Specific Variability and Assay-Dependent Effects of Gravity-Driven Dynamic Flow on Hepatocellular Responses to APAP and TGZ

After allowing the PHH cells to stabilize on the chips for 6 days, drugs were administered on Days 7, 9, and 11, with repeated dosing through Day 14. (**Figure 1A**). For the dynamic condition, a gravity-driven flow system with a rocker was used to generate bidirectional flow. The rocker was set to a ±7° tilt for 8 min, resulting in a fluid exchange volume of 45.5 µL over 8 min and an average flow rate of 5.9 µL/min. This cycle was continuous from Day 1 through Day 14. The average shear stress was 0.132 dyne/cm² over 8 min, with a maximum instantaneous flow rate of 61.9 µL/min and a maximum shear stress of 1.4 dyne/cm² (**Figure 1B**). ALB production, ALT release, and cell viability, assessed using Live/Dead staining, showed similar responses with some variation across the three PHH donors following treatment with two compounds of severe DILI concern, APAP and TGZ, at five concentrations (**Supplementary Figure 1**). Based on these results, we selected two concentrations for each compound that represented the lowest concentrations producing statistically significant changes relative to vehicle control. APAP concentrations of 8 and 40 mM and TGZ concentrations of 40 and 200 µM were subsequently used as DILI-relevant test concentrations.

Donor-specific differences were observed in the responses to APAP and TGZ treatment across the functional and cytotoxicity endpoints. Although APAP exposure generally resulted in concentration-dependent alterations in ALB production, ALT release, and cell viability, the magnitude of these responses varied among donors (**Figure 2A-I**). Donors 1 and 2 showed a trend toward decreased ALB production following APAP treatment under static conditions, whereas significant decreases were observed under dynamic conditions. Donor 3 exhibited a comparatively lower baseline ALB production and a less pronounced ALB response, with a significant decrease observed at 40 mM APAP only under static conditions (**Figure 2C**). Differences among donors were also evident in ALT release. Donors 1 and 2 showed marked increases in ALT levels at 8 and 40 mM APAP under both static and dynamic conditions, although the magnitude of the response varied between donors (**Figure 2D-F**). By comparison, Donor 3 showed no increase in ALT release under static conditions, even at the highest APAP concentration (40 mM), but showed a significant increase under dynamic conditions, highlighting donor-dependent differences in the observed toxic response (**Figure 2F**). At 40 mM APAP, all three donors showed a remarkable increase in ALT under dynamic conditions compared with static conditions. Cell viability was reduced at 40mM APAP concentration in all donors under both static and dynamic conditions (**Figure 2G-I; Supplementary Figure 2A**). Donor-specific differences with TGZ treatment were also influenced by the interpretation of toxic responses across individual assay endpoints (**Figure 1J-R**). ALB production showed distinct response patterns among donors. Donor 1 exhibited a concentration-dependent decrease in ALB production, particularly under dynamic conditions (**Figure 2J**), whereas Donor 2 showed a pronounced reduction at 200 µM TGZ under dynamic conditions but not static conditions (**Figure 2K**). Donor 3 had a relatively low baseline ALB production, making the magnitude of the treatment-related change less pronounced, and showed a more modest response to TGZ under static conditions but no change under dynamic condition (**Figure 2L**). Differences among donors were also evident in ALT release with TGZ treatment. Donor 1 showed a marked increase in ALT at 40 and 200 µM TGZ, particularly under dynamic conditions (**Figure 2M**) and Donors 2 and 3 showed increased ALT release at the highest concentration under dynamic conditions only (**Figure 2N-O**). Each donor showed a statistically significant decrease in viability at 40 and 200 μM TGZ under dynamic conditions, whereas under static conditions, a significant decrease was observed only at the highest concentration (200 μM) with three donors (**Figure 2P-R; Supplementary Figure 2B**). We confirmed how perfusion flow enhances the response to TGZ in the Liver-Chip.

**Figure 2:**
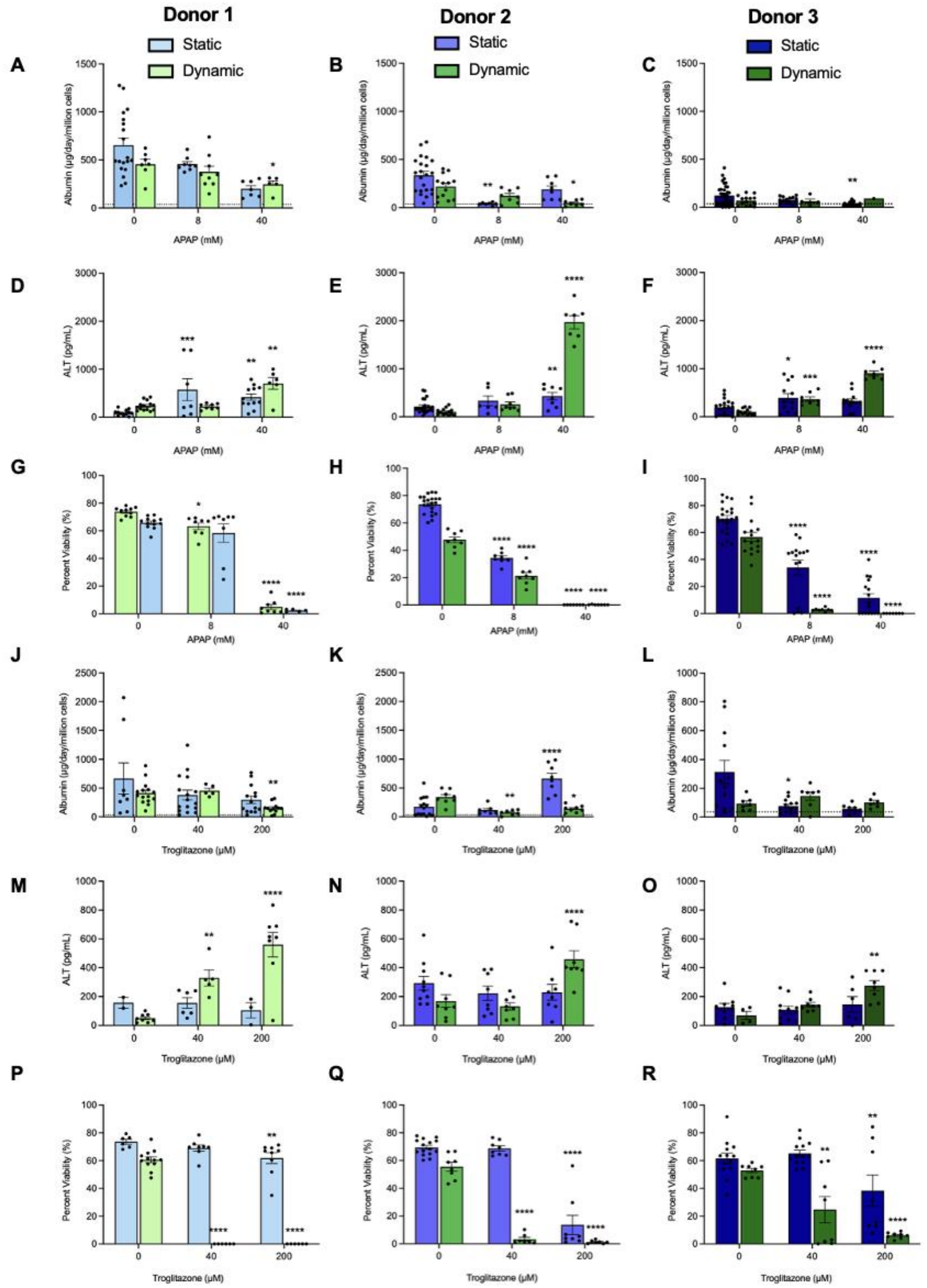
APAP- or TGZ - induced liver injury under static and dynamic flow conditions. Albumin production in response to APAP treatment from PHH donor 1-3 **A-C)** was measured on Day 7 post-treatment with APAP under static or dynamic flow conditions. Similarly, ALT secretion from PHH donor 1-3 **D-F)** was measured on Day 2 post-treatment with APAP under static or dynamic flow conditions. Percent viability G-I) was quantified on Day 7 post-treatment using PI/Hoechst signal for all donors in response to APAP. J-L) Albumin on Day 7 post-treatment, M-O) ALT secretion on Day 2 post-treatment, and P-R) viability on Day 7 post-treatment were all measured under dynamic or static conditions for donors 1-3 in response to TGZ treatment. Statistics: Two-way ANOVA, Dunnet’s test, Mean±SEM, *p<0.05, **p<0.005, ***p<0.0005, ****p<0.0001.

These findings indicate that donor-specific baseline characteristics and assay endpoint selection can substantially influence the apparent magnitude and interpretation of APAP and TGZ-induced hepatotoxicity, particularly under dynamic flow conditions. Therefore, interpretation of the hepatotoxicity with DILI compounds based on a single endpoint may be influenced by donor-dependent variability, whereas integrating multiple functional and cytotoxic endpoints provides a more comprehensive assessment of the toxic response.

Between the 3 evaluated donors (**Supplementary Table 1**), PHH Donor 1 demonstrated the most consistent treatment-related responses across ALB production, ALT release, and cell viability under both static and dynamic conditions. This consistency was further supported by the broader panel of functional and cytotoxic endpoints, including CYP3A4 activity, ATP release, and mitochondrial function markers MitoTracker and mitochondrial membrane potential (TMRM). APAP and TGZ produced concentration-dependent alterations across all endpoints, with dynamic flow generally producing more pronounced changes in toxicity-associated measures. TGZ at 200 µM resulted in marked decreases in ATP levels (**Fig. 3D**) and mitochondrial function, as assessed by MitoTracker and TMRM (**Fig. 3F, 3H, 3I**), under both static and dynamic conditions, whereas CYP3A4 activity (**Fig. 3B**) was decreased only under dynamic conditions. Overall, the TGZ-induced responses across these endpoints were more pronounced under dynamic conditions, suggesting that perfusion flow may enhance the hepatotoxic response to TGZ in the Liver-Chip. Similarly, 40 mM APAP induced pronounced reductions in CYP3A4 activity (**Figure 3A**), ATP levels (**Figure 3C**), and mitochondrial function with MitoTracker and TMRM (**Figure 3E**, **3G**, **3J**) under both static and dynamic conditions. Taken together, these findings demonstrate that Donor 1 provides a consistent and concordant hepatotoxicity profile across complementary functional and cytotoxicity endpoints, supporting its use for subsequent evaluation of DILI compounds under both static and dynamic culture conditions.

**Figure 3:**
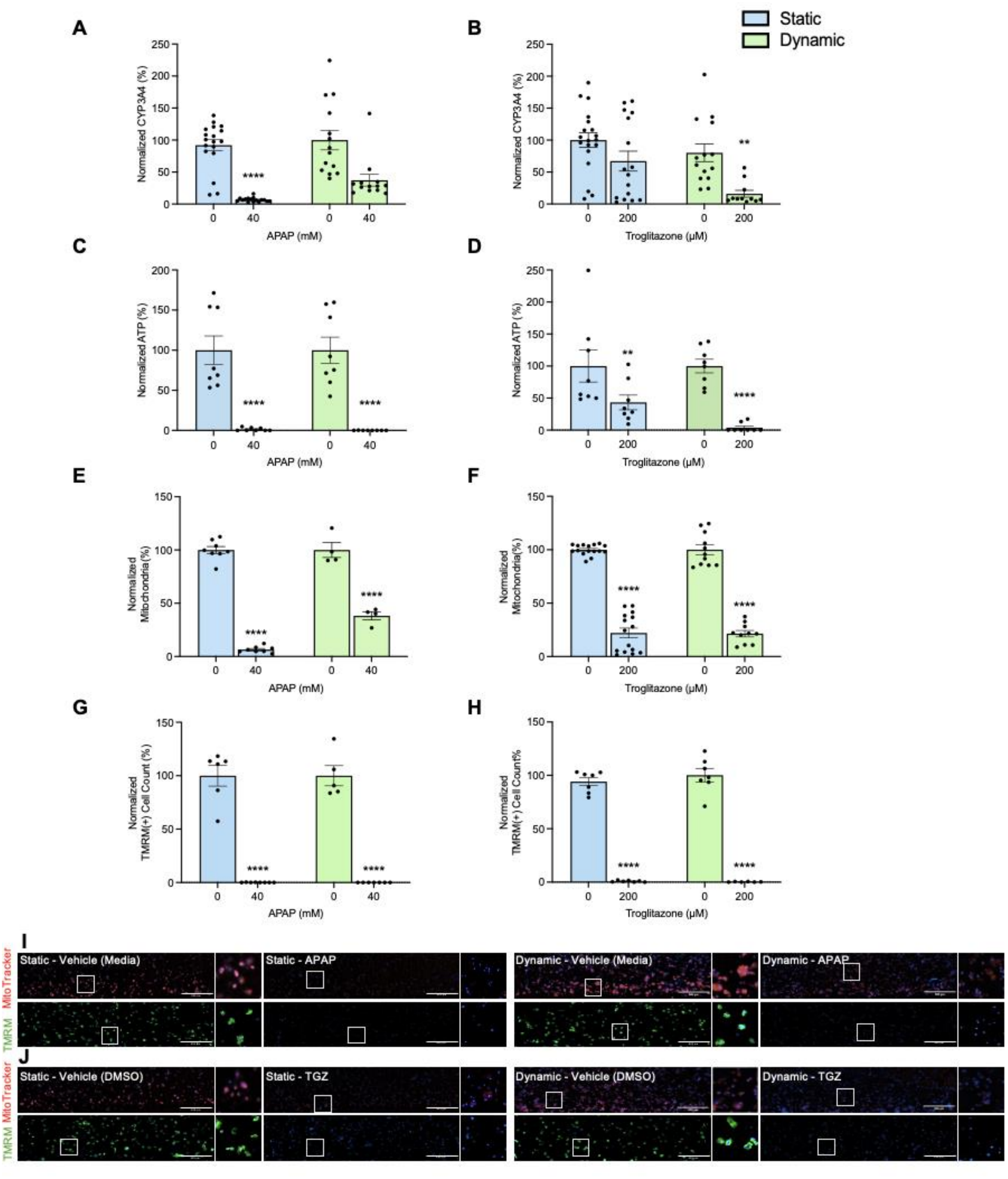
DILI modelling with PHH Donor 1 under static or dynamic flow conditions. CYP3A4 activity was measured on Day 7 post-treatment with **A)** APAP or **B)** TGZ under static or dynamic conditions. APAP caused similar decreases in CYP3A4 activity regardless of flow condition, whereas TGZ only caused a significant decrease in CYP3A4 activity under dynamic flow. Cells were lysed for ATP levels on Day 7 post-treatment with **C)** APAP or **D)** TGZ. APAP caused a significant decrease in ATP levels regardless of flow condition, whereas TGZ caused a more significant decrease under dynamic flow conditions. Mitochondrial health and membrane potential were measured through **I)** MitoTracker and **J)** TMRM staining and subsequent E-H) quantification in response to 7 days of APAP or TGZ treatment. Statistics: Two-way ANOVA, Dunnet’s test, Mean±SEM, *p<0.05, **p<0.005, ***p<0.0005, ****p<0.0001.

### Omics approaches such as transcriptomics and cell painting assay can improve the mechanistic resolution beyond cytotoxicity and functional measurements

#### Phenotypic characterization of APAP-induced DILI response

To further characterize APAP-induced phenotypic changes beyond conventional cytotoxicity and functional measurements, we applied an adapted Cell Painting assay to PHHs (PHH Donor 1) cultured in the Liver-Chip under dynamic flow conditions. The assay incorporated five fluorescent staining components targeting distinct cellular structures, including Concanavalin A (endoplasmic reticulum, GFP), SYTO14 (cytoplasmic RNA and nucleoli, YFP), MitoTracker (mitochondria, TRITC), phalloidin (F-actin cytoskeleton, CY5), and wheat germ agglutinin (WGA; plasma membrane and Golgi apparatus, CY5), with Hoechst 33342 used for nuclear staining (DAPI). Representative Cell Painting images across increasing APAP concentrations (0, 1.6, 8, and 40 mM) are shown in **Figure 4A**. APAP treatment produced progressive changes in cellular morphology and subcellular features across the five Cell Painting channels. Quantitative phenotypic profiling using CellProfiler further revealed APAP concentration-dependent changes across multiple cellular features (**Figure 4B**). A selection of morphological and intensity-based features highlighted alterations in cell size, shape, and intracellular fluorescence patterns with increasing APAP exposure (**Figure 4B, left**). To illustrate changes in staining intensity across different cellular compartments, integrated intensity was selected as a representative quantification metric for each of the five staining channels. Significant decreases in integrated intensity were observed in four channels beginning at 1.6mM APAP, with more pronounced reductions at 8 and 40 mM, whereas nuclear DAPI intensity remained largely unchanged (**Figure 4B, right**). These findings demonstrated that integrating Cell painting into the PHH Liver-Chip model captured multidimensional phenotypic changes to APAP exposure, providing complementary insights into drug-induced cellular responses beyond conventional functional measurements.

**Figure 4:**
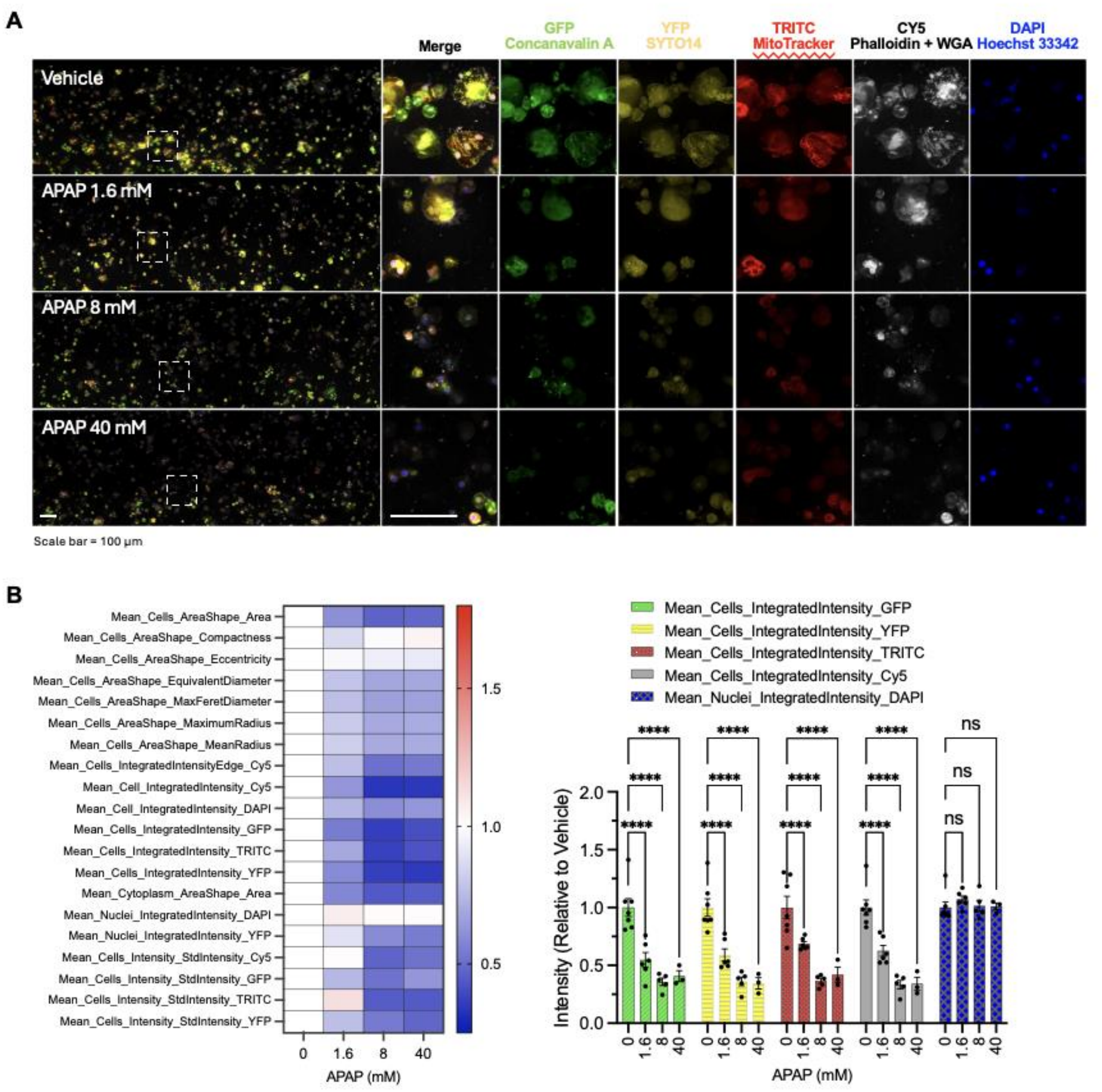
Cell painting analysis reveals mechanism of APAP-induced hepatotoxicity. Cell Painting-based phenotypic profiling of APAP-treated primary human hepatocytes in the Liver-Chip. A) Representative Cell Painting images of PHH Donor 1 cultured under dynamic flow conditions and treated with 0-40 mM APAP. The adapted staining panel captures cellular structures, including the endoplasmic reticulum (green), cytoplasmic RNA/nucleolus (yellow), mitochondria (red), F-actin/plasma membrane/Golgi apparatus (gray), and nuclei (blue). B) Quantification phenotypic profiling using CellProfiler. Left: heatmap showing selected morphological and intensity-based features across APAP treatment conditions. Right: bar graph showing integrated fluorescence intensity across the five staining channels. Data are presented as mean ± SEM, with n = 3–7. Statistical significance was determined by ordinary two-way ANOVA followed by Dunnett’s multiple comparisons test, comparing each APAP-tested group with the vehicle control. *p < 0.05, **p < 0.01, ***p < 0.001, and ****p < 0.0001.

#### Transcriptomic profiling of the liver MPS under APAP exposure

The RNA-seq data was generated using the improved OC-Plex^TM^ 8/32, a new device version with the same features as OC-Plex^TM^ 8/32 but only includes a reservoir. The prediction of hepatotoxicity following APAP treatment using the improved OC-Plex^TM^ 8/32 was confirmed using key biochemical assays, including ALB production, ALT release, and viability, with results comparable to those obtained using OC-Plex^TM^ 8/32. Using the improved OC-Plex^TM^ 8/32, ALB levels on Days 7, 9, 11, and 14 were maintained above the IQ-MPS guideline,^34^ while 40 mM APAP treatment resulted in decreased ALB production, increased ALT release, and reduced viability under dynamic conditions with PHH donor 1 (**Supplementary Figure 3A–C**).

We profiled vehicle- and APAP-treated chips (n=4 each; 8 mM APAP dosed on Days 7, 9 and 11, with all chips harvested on Day 14), together with four aliquots of the hepatocytes used to seed the chips on Day 0 (**Figure 5A**). All 12 libraries passed quality control (5.6–8.3 million assigned protein-coding counts). On the pre-specified gene panel, vehicle chips were highly concordant (median within-group Spearman ρ = 0.99), whereas APAP chips were more variable (ρ = 0.85). After 14 days of culture, 72% of the 12,037 expressed protein-coding genes in vehicle chips remained within two-fold of their Day 0 level, and expression rank was preserved (Spearman ρ = 0.90; **Figure 5B**). Correlation with GTEx human liver was similar for vehicle chips and fresh hepatocytes (ρ = 0.87 and 0.90 respectively). Of the 61 pre-specified genes covering drug metabolism and transport, mitochondrial function, and hepatic synthetic and metabolic function, 36 (59%) remained within two-fold of Day 0 (**Figure 5C**; **Supplementary Table 2A**). CYP3A4 (log2 ratio +1.96), CYP2B6 (+1.36) and the efflux transporters MDR1, BCRP, and MRP2 (+1.05 to +1.47) increased in expression. Respiratory-chain gene expression was maintained or slightly higher, whereas CYP2E1 (−3.45), the uptake transporter OATP1B3 (−2.73), PCK1 (−2.99) and the fibrinogens (−1.5 to −1.9) decreased (**Figure 5C**; **Supplementary Table 2A**). These findings were consistent with MRP2 expression observed by immunofluorescence (**Figure 1H**) and CYP3A4 and CYP2B6 expression measured by qPCR (**Figure 1F**).

**Figure 5:**
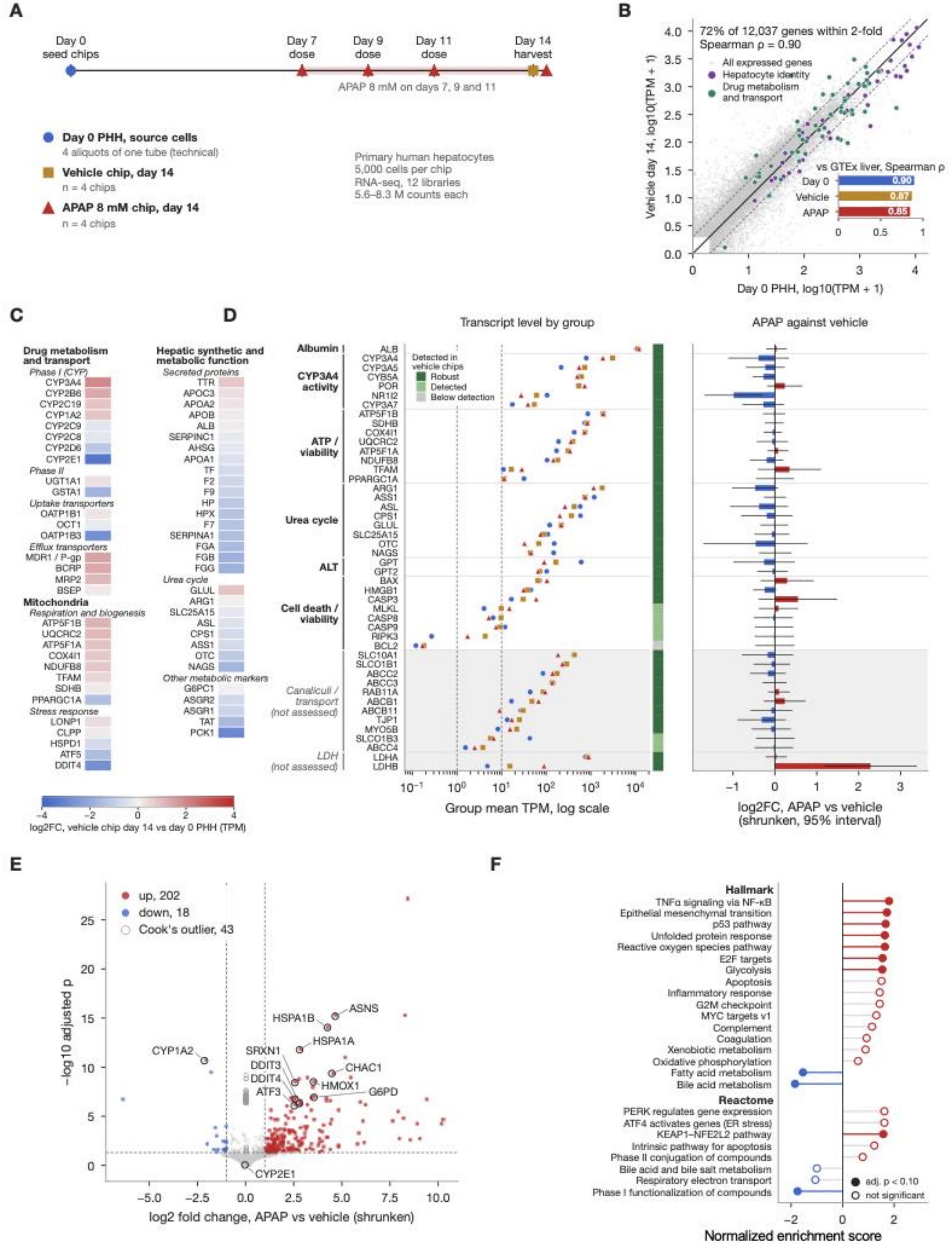
Transcriptomic readout of the liver MPS under APAP exposure. **A)** Study design. Primary human hepatocytes (5,000 cells per chip) were cultured for 14 days, and 8 mM APAP was dosed on Days 7, 9 and 11. Vehicle- and APAP-treated chips (n = 4 each) were harvested on Day 14. Four aliquots of the hepatocytes used to seed the chips served as the Day 0 reference. Group symbols and colors apply to all panels. **B)** Expression in Day 14 vehicle-treated chips against Day 0 hepatocytes, shown as group mean TPM. Grey, all 12,037 expressed protein-coding genes; purple and green, pre-specified hepatocyte-identity and drug-metabolism genes, respectively. Solid line, equality; dashed lines, two-fold. Inset, Spearman correlation of each group with GTEx human liver. **C)** Change in Day 14 vehicle-treated chips relative to Day 0 hepatocytes (log2 ratio of group mean TPM). Genes are grouped as drug metabolism and transport, mitochondria, and hepatic synthetic and metabolic function, each showing all genes of the corresponding pre-specified panel categories. CPS1, also listed as a metabolic marker, is shown under the urea cycle. The Day 0 reference consists of four aliquots of a single vial, so the comparison indicates direction of change. **D)** Transcripts linked to functional endpoints. Left, group mean TPM (log scale); the strip shows the detection call in vehicle chips (robust, TPM ≥ 10 with ≥ 5 counts in at least three of four chips; detected, TPM ≥ 1 with ≥ 2 counts in at least two chips). Right, shrunken log2 fold change, APAP versus vehicle, with 95% interval. Shaded, endpoints not assessed in this study (canaliculi/transport, LDH). **E)** Differential expression, APAP versus vehicle: shrunken log2 fold change against adjusted p-value; 202 genes up and 18 down (adjusted p < 0.05, |log2 fold change| > 1). Labelled points are pre-specified panel genes. Open grey circles mark 43 genes flagged as outliers by Cook’s distance; each had at least 89% of its counts in a single chip, and none was differentially expressed. **F)** Gene set enrichment on the ranked APAP response. Every set of the pre-specified Hallmark and Reactome lists is shown, regardless of statistical significance. Filled, adjusted p < 0.10; open, not significant.

Of the 33 RNA transcripts underlying the functional endpoints assessed in this study, 32 were detected; canalicular transport- and LDH-related genes were excluded because these endpoints were not assessed in this study. Of these 32 transcripts, 28 were robustly detected in vehicle-treated chips on Day 14. Compared to vehicle-treated chips using shrunken log₂ fold changes (FCs) and 95% intervals, APAP-treated chips revealed decreasing trends or significant decreases in genes associated with CYP3A4-mediated drug metabolism (CYP3A4, CYP3A5, CYP3A7, and NR1I2), mitochondrial function and viability (NDUFB8), and the urea cycle (ARG1, ASL, CPS1, GLUL, and SLC25A15). In contrast, the cell-death-related gene BAX, the apoptosis-related gene CASP3, and the LDH-related gene LDHB showed robust increases in expression following APAP treatment (**Figure 5D; Supplementary Table 2B**). ALB and ALT transcript levels did not change following APAP treatment. Consistent with these findings, at 8 mM APAP, ALB levels showed a nonsignificant decreasing trend and ALT levels remained unchanged while 40 mM APAP, ALB levels decreased significantly and ALT levels increased (**Figures 2A and 2D**). In contrast, the genome-wide response was pronounced: 220 genes changed (adjusted p < 0.05, |log2 fold change| > 1; 202 up, 18 down; **Figure 5E**; **Supplementary Table 2C**). All 220 retained their direction of change under alternative normalizations, and 213 moved in the same direction in all four APAP chips. The most strongly induced panel genes belonged to the integrated stress response (ASNS +4.7, CHAC1 +4.5, DDIT3 +2.8; shrunken log2 fold change), the heat shock response (HSPA1B +4.3) and the NRF2 antioxidant battery (HMOX1 +3.5), whereas CYP1A2 (−2.1) and CYP2C19 (−1.6) decreased. Gene set enrichment confirmed these programmes (**Figure 5F; Supplementary Table 2D**). TNF-α signaling via NF-κB, p53, the unfolded protein response, reactive oxygen species and KEAP1–NFE2L2 signaling increased, and bile acid and fatty acid metabolism and phase I functionalization decreased (adjusted p < 0.10; 61 of 1,077 sets significant overall, **Supplementary Table 2E**). CYP2E1, an important drug-metabolizing enzyme converting APAP to N-acetyl-p-benzoquinone imine (NAPQI), was not changed by 8 mM APAP (−0.03 [−0.43, 0.36]) (**Figure 5E).** This finding is consistent with previous reports that APAP-induced toxicity in vitro liver models typically requires approximately 10 mM or higher, at which toxicity can occur largely independently of CYP-mediated bioactivation, ^41^ We consider this signature to reflect a stress response to APAP exposure rather than a specific readout of NAPQI-driven injury.

## Discussion

Our findings demonstrate that the primary human hepatocyte Liver-Chip can maintain hepatic function while detecting drug-induced changes across complementary measures of hepatocyte function and injury. The maintenance of functional markers during the culture period supports the stability of the hepatic model, while the responses to APAP and TGZ demonstrate its ability to detect compound- and condition-dependent hepatotoxic effects. These findings are consistent with previous studies demonstrating the utility of advanced hepatic culture systems and Liver-Chip platforms for maintaining human hepatic function and evaluating drug toxicity.^8,9,12^

An important finding was the presence of donor-dependent differences in hepatotoxic responses. Although the overall hepatic phenotype was maintained across donors, the magnitude and sensitivity of individual endpoints varied between donors. Such variability is expected for primary human hepatocytes and reflects biological differences that may contribute to differences in human drug responses.^11,16–18^ Large-scale studies using PHHs from multiple donors have demonstrated substantial interindividual variability in toxicodynamic responses, while small donor panels can underestimate the extent of population variability.^16,42,43^ Incorporating multiple donors may therefore provide a more informative assessment of the robustness and biological range of a human-relevant Liver-Chip model rather than relying on a single donor.^44^

Comparison of static and dynamic culture conditions further demonstrated that the culture microenvironment can influence hepatotoxic responses. ^45–47^ Dynamic flow can alter nutrient and oxygen transport, metabolite removal, drug exposure, and cellular phenotype and may therefore contribute to differences between static and dynamic culture conditions.^10–12^ The Liver-Chip systems provide an opportunity to incorporate these physiological features in *in vitro* models, although increased system complexity can also introduce additional sources of variability that require systematic characterization.^19,48^ In the present study, selected endpoints showed condition-dependent responses, suggesting that the physiological microenvironment may influence specific aspects of drug-induced hepatotoxicity. ALT release in response to TGZ, for example, was only significantly increased under dynamic culture conditions. Similarly, ALT release in response to APAP under dynamic culture was as or more significant than static culture across all 3 donors. Dynamic perfusion enhanced ALT responses to selected hepatotoxicants, further highlighting the influence of the culture microenvironment on the sensitivity of functional injury readouts.

Dynamic culture has the same effect on other endpoints, like CYP2B6 expression. A ∼50% increase on Day 14 was observed under dynamic conditions as compared to static conditions. This CYP isoform metabolizes 2-10% of all clinically available drugs,^40^ demonstrating the necessity of dynamic culture conditions. Without media flow, the hepatotoxicity of TGZ may have been missed or a reduction in drug metabolism may have been observed.

The use of complementary endpoints provided a more comprehensive characterization of compound-specific hepatotoxicity than any individual measurement alone. ^44,49^ Under dynamic conditions, both APAP and TGZ produced significant differences as compared to the vehicle control across ALB, ALT, viability, mitochondrial function, CYP3A4 activity, and ATP. These findings highlight that hepatotoxic responses were not uniformly reflected across all functional and cellular endpoints. This observation is consistent with the multifactorial nature of DILI and supports the use of complementary measurements to capture different aspects of hepatocyte dysfunction and injury.^3,4,29,50^ Rather than relying on a single marker of cytotoxicity, the combined assessment of hepatic function, cellular injury, viability, mitochondrial responses, and energy status can provide a more comprehensive characterization of compound-induced cellular stress.^12,51^

The incorporation of Cell Painting further increased the phenotypic resolution of the Liver-Chip model. Cell Painting captures changes in cellular morphology across multiple subcellular compartments and can identify phenotypic responses that may not be apparent from conventional functional or viability assays. ^28,52^ Importantly, a recent large-scale study in PHHs demonstrated that Cell Painting detected compound-induced bioactivity at lower concentrations than standard cytotoxicity assays and provided information relevant to mode of action.^28^ These findings support the use of high-content phenotypic profiling as a complementary approach for characterizing drug-induced responses rather than as a replacement for conventional functional measurements. Transcriptomic profiling provided an additional molecular layer of characterization. Interindividual differences in transcriptional responses among PHH donors can be substantial, and high-throughput transcriptomics has been used to quantify variability in toxicity-related stress responses across large donor panels.^16^ ^42^ Combining transcriptomic information with phenotypic and functional measurements may therefore help identify molecular pathways associated with observed cellular responses and distinguish compounds that produce similar functional outcomes through different biological mechanisms. More broadly, integration of multiple data types is consistent with the development of data-rich NAMs intended to provide more comprehensive and mechanistically informative evidence for human safety assessment.^4,13^

The multidimensional strategy used here is also relevant to the emerging regulatory framework for NAMs. The FDA’s 2026 draft guidance emphasizes scientific principles for NAM characterization and validation, including the definition of a CoU, Human Biological Relevance, Technical Characterization, and Fit-for-purpose validation, and the integration of the scientifically appropriate evidence to support regulatory decision-making.^15^ The use of primary human hepatocytes provides a human biological context, while evaluation across donors, culture conditions, and complementary endpoints provides information relevant to biological variability and technical characterization. Importantly, the present findings should not be interpreted as establishing the Liver-Chip as a universal replacement for animal testing. Rather, they support its continued development as a human-relevant platform capable of generating complementary and mechanistically informative evidence within a defined DILI CoU. FDA’s guidance similarly emphasizes that the suitability of a NAM should be considered in relation to its specific application and the overall weight of evidence.

From a qualification and regulatory perspective, several recent developments highlight the growing recognition of human-relevant NAMs for DILI assessment. In September 2024, the FDA’s Innovative Science and Technology Approaches for New Drugs (ISTAND) Pilot Program accepted the first Letter of Intent (LOI) for an organ-on-a-chip technology designed to predict human drug-induced liver injury (DILI).^53^ The proposed Liver-Chip drug development tool (DDT) is intended to assess DILI risk in adults and potentially generate data relevant to investigational new drug (IND) submissions.^53^ Importantly, acceptance of an LOI represents the initial stage of the ISTAND qualification process and does not itself constitute qualification of the DDT for regulatory use. The subsequent qualification process includes development and submission of a Qualification Plan followed by a Full Qualification Package.^54^

More recently, in June 2026, the FDA accepted the first LOI for an in-silico DDT under the ISTAND Program to help predict DILI.^55^ This AI-driven Digital Liver Model is intended to predict DILI by comparing chemical structures of new drug candidates with historical reference drugs with known DILI risk and is intended to complement other approaches within a weight-of-evidence framework. Together, these developments illustrate increasing regulatory interest in complementary NAMs, including organ-on-a-chip and computational approaches, for human DILI risk assessment.

In parallel with these regulatory developments, collaborative efforts are being established to evaluate the reproducibility, performance, and regulatory applicability of liver MPS. Xellar Biosystems is participating in the 3Rs Collaborative (3RsC)-led cross-platform evaluation in collaboration with the FDA Center for Drug Evaluation and Research (FDA-CDER), which evaluates multiple commercially available liver MPS platforms using harmonized experimental procedures, blinded same compounds, common endpoints, and independent or data analysis across 8 MPS platforms. This initiative is intended to build confidence in the use of liver MPS for DILI assessment and to generate evidence relevant to a defined CoU.^56^ Such collaborative and cross-platform efforts are important for establishing performance expectations, understanding inter-platform variability, and generating evidence needed to support the broader regulatory adoption of Liver-Chip technologies.

In addition, Xellar Biosystems’ Liver-Chip for a drug development tool has now had its LOI accepted by the FDA ISTAND Pilot Program for the evaluation of a human-relevant approach to DILI risk assessment. ^53^ Importantly, acceptance of the LOI represents an initial step in the ISTAND qualification pathway and does not yet constitute qualification of the tool for regulatory use. Nevertheless, participation in the 3RsC-led cross-platform evaluation and acceptance of the LOI by the FDA ISTAND Program represent important milestones toward establishing confidence in the performance and potential regulatory utility of the Xellar Liver-Chip platform for DILI assessment.

### Limitation of the Study

Although this study focused on validating with different PHH donors and integrating a multifactorial approach to provide comprehensive and mechanistically informative evidence for human safety assessment, several limitations should be considered. First, the study evaluated a limited number of PHH donors, with limited racial diversity, as well as a limited number of compounds.^57^ Consequently, the findings may not fully capture the biological and chemical diversity relevant to clinical DILI. Further studies using a larger and more diverse panel of PHH donors, including greater representation of diverse genetic and demographic backgrounds, and a broader range of compounds will be needed to establish the generalizability and robustness of these findings. Inter-individual differences in PHH susceptibility to drug-induced toxicity have been reported and can depend on both the compound and duration of exposure, highlighting the importance of evaluating a broader and more diverse donor population.^16,17,58^ Further studies are needed to evaluate model performance across broader chemical spaces, establish inter-donor and inter-laboratory reproducibility, and better define the relationship between in vitro responses and clinical outcomes using a larger and more diverse panel of PHH donors. In addition, the current PHH-based model does not fully recapitulate the multicellular environment of the human liver. Incorporation of non-parenchymal cell types, including liver sinusoidal endothelial cells, hepatic stellate cells, and Kupffer cells, may further increase biological complexity and enable investigation of cell–cell interactions and immune-mediated mechanisms of liver injury.^30,44,48^

Overall, this study demonstrates the value of combining primary human hepatocytes, multiple culture conditions, orthogonal functional endpoints, high-content phenotypic with imaging-based analysis, and molecular profiling for characterization of Liver-Chip-based DILI responses. This multidimensional approach provides complementary information on hepatocyte function, cellular injury, phenotypic changes, molecular responses, and signaling pathways, and may support the development of Liver-Chip platforms as fit-for-purpose NAMs for DILI assessment.

## Methods

Detailed methods are provided in the online version of this paper and include the following:

### Key resource Table

| **REAGENT or RESOURCE** | **SOURCE** | **IIDENTIFIER** |
|---|---|---|
| **Antibodies** |  |  |
| MRP2 | Abcam | Cat # ab3373 |
| **Fluorescent probes** |  |  |
| MitoTracker | Thermo Fisher | Cat # M7510 |
| TMRM | Thermo Fisher | Cat # I34361 |
| **Cell Painting reagents** |  |  |
| MitoTracker | Thermo Fisher | M7510 |
| Wheat-Germ Agglutinin | Thermo Fisher | W32466 |
| Phalloidin Alexa Fluor 633 | Thermo Fisher | A22284 |
| Concanavalin A Alexa Fluor 488 | Thermo Fisher | C11252 |
| SYTO14 | Thermo Fisher | S7576 |
| **Biological samples** |  |  |
| Primary Human Hepatocytes | LifeNet | Lot # 2214843-01 |
| Primary Human Hepatocytes | LifeNet | Lot # 2211419-01 |
| Primary Human Hepatocytes | LifeNet | Lot# 1916311-01 |
| **Commercial Assays** |  |  |
| ALB | RayBiotech | Cat # ELH-Albumin |
| ALT | Abcam | Cat # ab234578 |
| CYP3A4/ATP | Promega | Cat # V9001 / G9681 |
| EnzyChrom Urea Assay Kit III | BioAssay Systems | Cat # EUR3-100 |
| **Software** |  |  |
| GraphPad Prism 10 | GraphPad | http;//www.graphpad.com |
| MetaXpress | Molecular Devices | https://www.moleculardevices.com |
| CellProfiler (Version 4.2.8) | Broad Institute | https://cellprofiler.org |

### Methods details

#### Liver Chip culture and dynamic flow condition

OC-Plex^TM^ 8/32 microfluidic devices were cultured as published previously ^31^. Three healthy primary human hepatocyte (PHH) donors were obtained from LifeNet Health Sciences to assess donor specific responses (**Supplementary Table 1**). All donors were seeded using complete PHH media with 10% Fetal Bovine Serum (FBS) (ThermoFisher, Cat # A5256801).^31^ On Day 1 of culture, the OC-Plex^TM^ 8/32 devices were connected to reservoirs and placed in a device carrier. Once assembled, the devices were then primed with media to remove any bubbles and to allow media to flow. These carriers were then placed on a rocker (Next advance, RoboRocker 212-PL) to initiate a gravity-driven dynamic or static conditions (**Figure 1A**). The rocker was set to a flow rate of 2.7 µL/min, a tilt angle of 7°, and a hold time of 8 minutes under bidirectional flow conditions. The fluid exchange volume was 45.5 µL over 8 minutes. The average flow rate was 5.9 µL/min, and the average shear stress was 0.132 dyne/cm² over the 8-minute cycle. The maximum instantaneous flow rate was 61.9 µL/min, with a corresponding maximum shear stress of 1.4 dyne/cm² (**Figure 1B**). The total effluent volume of each chip was 400 µL. On Day 2 of culture, the media was changed to FBS-free culture media. Devices were imaged and any chips which had gel overfills, underfills and/or bubbles were excluded from the study as published previously ^31^. On Day 7 of culture, the chips were treated continuously until Day 14 with two high DILI compounds, Acetaminophen (APAP) or Troglitazone (TGZ), to establish the DILI model in the Liver-Chip. The chips were treated with two compounds for up to 7 days with repeated dosing on Days 7, 9, and 11. Effluent was collected on Days 7, 9, 11 and 14 to assess functional markers such as Albumin (ALB), and Alanine aminotransferase (ALT), and urea production. At the terminal endpoint on Day 14, the cells were stained for multidrug resistance-associated protein-2 (MRP-2), Propidium Iodide (PI) and Hoechst 33342 for assessment of viability, Tetramethylrhodamine, methyl ester (TMRM) for assessment of mitochondrial membrane potential and Mitotracker™ to label live mitochondria. Additional markers such as CYP3A4 activity, ATP release were also assessed at the terminal endpoint. Chips were also stained with Cell Painting markers for phenotypic analysis. Gene expression of Phase 1 drug-metabolizing enzymes was quantified by qPCR in vehicle-treated chips throughout the 14-day culture period under static and dynamic conditions. In additional, transcriptomic analysis was performed on Day 14 vehicle - treated and APAP (8mM) - treated chips, with Day 0 PHH serving as the baseline reference.

#### Biochemical Assays

Cell culture supernatant was analyzed to quantify ALB production as a general measure of hepatocellular functionality and ALT release, which is used clinically as a measure of liver damage on Days 14 and 9 respectively using sandwich ELISA kits for ALB (Ray Biotech, ELH-Albumin-1) and ALT (Abcam, ab234578) according to vendor-provided protocols. Frozen (−80 °C) samples were thawed at 4 °C or on ice prior to assay and sample dilutions were prepared 1:200 for ALB and undiluted for ALT assays. Absorbance at 450 nm was measured using the SynergyNeo Microplate reader (BioTek). Urea assay was performed on Days 9,11, and 14 samples using the EnzyChrom Urea Assay Kit III according to the manufacturer’s instructions.

#### Mitotracker™ staining and image analysis

On Day 14, 7 days after drug treatment, cells were stained with 2 µM Mitotracker™ (Invitrogen, M7510) and 10 µM Hoechst 33342 for 2 hours at 37°C. Imaging was performed on an Agilent BioTek Lionheart LX Automated Microscope with a 4x objective. Image analysis was conducted in Agilent BioTek Gen5 software involving Hoechst-based nuclear segmentation to create a primary mask, followed by intensity thresholding of Mitotracker signal to generate a secondary mask for mitochondrial quantification.

#### TMRM staining and image analysis

On Day 14, 7 days after initiation of the drug treatment, cells were stained with 0.125 µM TMRM (Thermo Fisher, I34361) and 10 µM Hoechst 33342 for 2 hours at 37°C as per previous publication.^31^Imaging was performed using an Agilent BioTek Lionheart LX automated microscope equipped with a 4× objective. Image processing and analysis were conducted in Agilent BioTek Gen5 software. Hoechst staining was used to segment individual nuclei and establish the primary mask, followed by threshold-based segmentation of TMRM fluorescence to generate a secondary mask for assessment of mitochondrial membrane potential.

#### CYP3A4 activity assay and ATP assay

CYP3A4 enzyme activity was measured using a non-lytic, bioluminescence-based P450-Glo^TM^ CYP3A4 Assay kit (Promega, V9001) as per previously published protocol^31^. On Day 14, 7 days after initiation of the drug treatment, the culture medium was replaced with serum-free medium containing 3 μM Luciferin-IPA and incubated for 1 h. The resulting medium was transferred to white-walled microplates (Corning), followed by addition of an equal volume of Luciferin Detection Reagent. After a 20 min equilibration at 37°C, luminescence was quantified using a Synergy Neo2 multimode plate reader (Agilent BioTek). Following effluent collection and the CYP3A4 activity assay, the chips were treated with 100µL of the CellTiter-Glo® 3D reagent (Promega, G9681) and incubated for 1 hour on a rocker. After incubation, the cell lysates were collected from the chips, and ATP luminescence was measured using the SynergyNeo Microplate reader (BioTek).

#### Live/dead staining and image analysis

On Day 14, 7 days after initiation of the drug treatment, viability was performed using Hoechst 33342 (Thermo Scientific, 62249, 10 μM final concentration for 2 hours) and Propidium Iodide (Thermo Fisher, P1304MP, 3 µM final concentration for 2 hours). Methods for imaging and further image analysis was performed as described in previous publication. ^31^ Fluorescence images were acquired using an Agilent BioTek Lionheart LX Automated Microscope with a 4× objective. The staining and imaging conditions were selected based on previously established conditions that were shown not to adversely affect cell viability [8]. For image analysis, regions of interest (ROIs) were defined, and individual cells were identified by fluorescence intensity-based segmentation. Briefly, Hoechst 33342 fluorescence was used to generate a nuclear mask for cell segmentation. Cell viability was subsequently assessed based on the fluorescence intensities of Propidium iodide (PI) and Hoechst 33342 within the segmented cell areas. Cells exhibiting no detectable PI signal and strong Hoechst 33342 staining were classified as viable, whereas cells showing PI fluorescence or weak Hoechst 33342 staining were classified as non-viable. Cell viability was calculated as the percentage of the total cell area classified as viable relative to the total area of all segmented cells. Relative cell viability was calculated by normalizing the viability of each sample to the mean viability of the corresponding vehicle control, which was set to 100%.

#### qPCR for mRNA gene expression of Phase 1 drug-metabolizing enzymes

On Days 4,7,11, and 14, vehicle-treated cells were retrieved from the collagen using 8 mg/mL Collagenase (Gibco, 17100017) prior to lysis. The Day 0 cell pellet and lysates collected on each subsequent day from eight chips under both static and dynamic conditions were pooled separately. Total RNA was isolated using PureLink RNA Mini kit (Thermo Fisher Scientific, 12183025) and reverse transcribed to cDNA using the OmniScript RT kit (Qiagen,205111). qRT-PCR was performed using TaqMan Fast Advanced Master Mix (Applied Biosystems, 4444557) and TaqMan Gene Expression Assays (Thermo Fisher Scientific, 4331182) in QuantStudio™ 7 Pro System (Thermo Fisher Scientific). Relative gene expression was calculated using 2-ΔΔCt method^59^. The following primers (Thermo Fisher) were used to quantify the expression of major CYP isoforms: CYP3A4 (Assay ID: Hs00604506_m1), CYP1A2 (Assay ID: HS00167927_m1), CYP2B6 (Assay ID: Hs04183483_g1), CYP2C9 (Assay ID: Hs02383631_s1), CYP2D6 (Assay ID: Hs04931916_gH). GAPDH (Assay ID: Hs02786624_g1) was used as an internal control.

#### Cell Painting assay and imaging analysis

Cell Painting staining workflow was performed with modifications from the established protocol to accommodate the 3D organ-on-chip culture environment. Live cells were stained with MitoTracker Orange CMTMRos (Thermo Fisher, M7510; 2 µM) for 2 hours at 37°C and 5% CO2 with gentle rocking. Samples were washed 3 times with HBSS and fixed with 3.7% paraformaldehyde (Thermo Fisher, J61984.AP) for 1 hour at room temperature in the dark. Following fixation, sampels were washed twice with HBSS and stained with Alexa Fluor 633 phalloidin (Thermo Fisher, A22284; 165 nM), Alexa Fluor 647–conjugated wheat-germ agglutinin (WGA; Thermo Fisher, W32466; 1.5 μg/mL), Alexa Fluor 488–conjugated concanavalin A (Thermo Fisher, C11252; 50 μg/mL), SYTO14 Green Fluorescent Nucleic Acid Stain (Thermo Fisher, S7576; 6 μM), and Hoechst 33342 (Thermo Fisher, 62249; 1 μM) in PBS containing 1% BSA and 0.1% Triton X-100. Samples were incubated for 4 days at 4°C in the dark, followed by three washes with washing buffer (0.1% Triton X-100 in PBS) and a final PBS wash. Samples were maintained in PBS until imaging. Imaging was performed on an ImageXpress Micro Confocal high-content imaging system (Molecular Devices) using a 20× 0.75NA objective. Z-stacks of 60 slices at 2.5 µm step size were acquired at each imaging site in five channels: DAPI (Hoechst 33342), GFP (concanavalin A), YFP (SYTO14), TRITC (MitoTracker Orange), and CY5 (phalloidin and WGA). Shading correction and background subtraction were applied to each image, and a maximum intensity projection was generated for each z-stack for downstream image analysis.

Maximum intensity projection images were analyzed using CellProfiler (version 4.2.8). Image intensities were first rescaled for segmentation only; all features’ measurements were performed on the original, unscaled images. Nuclei were segmented from the Hoechst (DAPI) channel as primary objects. Whole-cell boundaries were then identified as secondary objects from the SYTO14 channel (YFP), using the nuclei as seeds, and the cytoplasm was defined as the tertiary object (cell minus nucleus). Segmented objects were filtered by size and shape to remove debris and segmentation artifacts. For each cell, nucleus, and cytoplasm compartment, morphological (size and shape), intensity, texture, and granularity features were extracted across channels.

#### RNA-sequencing and transcriptomic analysis

On Day 0, 1×10^6^ PHH were pelleted and snap frozen for downstream analysis of baseline gene expression. Chips (n=4 each) were treated with 8 mM APAP or left untreated for 7 days. On day 7 post-treatment, chips were washed with DPBS. Any remaining DPBS was aspirated from the channel. 100 µL TriZol was split between the perfusion channel and ECM ports of each chip to begin lysing the gel. The TriZol suspension was collected from each chip independently in an RNAse-Free Eppendorf tube. An additional 100 µL was added as above, but this time the suspension was pipetted back and forth across the channel until the gel became detached. Full lysis and recovery of the gel was confirmed using a microscope. The volume of each tube was brough up to 500 µL with TriZol, allowed to incubate for 5 min, and then samples were vortexed gently. Samples were flash frozen and shipped on dry ice to ATG Lifetech, Inc (Seoul, Republic of Korea).

Total RNA was isolated from the TRIzol lysates with the Direct-zol RNA Miniprep Kit (Zymo Research, Cat. No. R2052) according to the manufacturer’s instructions, including on-column DNase I treatment. Because RNA from the chip samples was below the quantification range of the Qubit RNA HS assay, a fixed volume of eluate (2 µL) was used for synthesis from each chip, and 5 ng of total RNA from each day 0 hepatocyte sample. cDNA synthesis and library construction were performed with the RTAG™ mRNA Library Prep Kit (ATG Lifetech Inc, Seoul, Republic of Korea; Cat. No. LP-T0030), using 5 ng of cDNA, quantified by Qubit dsDNA assay, for library construction of every sample. Libraries were sequenced on the NovaSeq X Plus (Illumina, San Diego, CA, USA) with 150 bp paired-end reads. Raw reads were randomly subsampled to 20 million read pairs per sample, trimmed (Trimmomatic v0.39), aligned to GRCh38.p14 (STAR v2.7.10a). PCR duplicates were removed with MarkDuplicates (GATK v4.6.1.0) and read pairs were counted on GENCODE v48 basic genes with htseq-count (v1.99.2; unstranded). Day 0 and chip samples were processed with the same pipeline and versions. Analyses were restricted to protein-coding genes, and libraries yielded 5.6–8.3 million assigned counts. Transcripts Per Million (TPM) was computed with union-exon gene lengths from the same GENCODE v48 basic annotation. APAP and vehicle-treated chips (eight libraries) were compared with DESeq2 (v1.46.0) after removing genes with fewer than 10 total counts. Log2 fold changes were shrunk with apeglm (v1.28.0) and reported with 95% intervals (shrunken estimate ± 1.96 posterior standard deviations); Cook’s-distance outlier filtering was not applied. Differentially expressed genes were defined as adjusted p < 0.05 and |shrunken log2 fold change| > 1. Direction was confirmed under alternative normalizations (220 of 220 genes stable) and across individual chips (213 of 220 moving in the group direction in all four APAP chips). Genes were ranked by shrunken log2 fold change and tested with fgsea (v1.32.4; set size 15-1,000) against the MSigDB Hallmark and Reactome collections (msigdbr v25.1.1). P-values were adjusted by the Benjamini–Hochberg method across all 1,077 sets tested together and sets with an adjusted p-value below 0.10 were considered significant.

#### Statistical Analysis

Results are presented as mean ± SEM. For each treatment, eight replicate chips were used per experimental round. A total of eight independent experimental rounds were conducted, with each round comprising independently seeded and cultured primary human hepatocytes (PHH) in independent chips. Data from independent experimental rounds were combined for analysis, with 2–3 independent experimental rounds represented for each treatment where applicable. Additional chips within each experimental round were used as vehicle controls (n = 8–12). For endpoints measured at a single time point, statistical differences among multiple groups were evaluated using one-way analysis of variance (ANOVA), followed by Dunnett’s multiple-comparison test to compare each drug treatment group with the corresponding vehicle control. For endpoints measured across multiple time points or under different flow conditions, two-way ANOVA followed by Dunnett’s multiple-comparison test was used to assess differences between each drug treatment and the corresponding vehicle control at each time point. Comparisons between the two groups were performed using Welch’s unpaired t-test. A p-value < 0.05 was considered statistically significant. Statistical significance is indicated as follows: \**p* < 0.05, \*\**p* < 0.01, \*\*\**p* < 0.001, and \*\*\*\**p* < 0.0001. Samples without statistically significant differences are not labeled. Outliers were iteratively identified and removed using Dixon’s Q test (α = 0.05) within each drug and dose group. Prior to outlier analysis, chips that failed predefined quality-control criteria, including underfilled or overfilled chips, were excluded. Biochemical assay measurements were also excluded when the coefficient of variation (CV) exceeded 20% between assay replicates, where applicable.

## Resource availability

### Lead contact

Further information and requests for resources and reagents should be directed to and will be fulfilled by the lead contact, Ji Hye Seo.

### Materials availability

This study did not generate new unique reagents.

### Data and code availability

- All data are available upon resealable requests to the lead contact, Ji Hye Seo
- No custom code was generated in this study
- Any additional information required to reanalyze the data reported in this work paper is available from the lead contact upon request.

## Author contributions

X.X. and JH.S conceptualized the study. JH.S. designed and supervised the study, interpreted the data, generated the final figures, and wrote the manuscript. G.K., M.B.A., and J.T.C. contributed to chip seeding, maintenance, drug administration, chip sampling, and biochemical assays. YC.Y. conducted the Cell Painting assay and analysis. JH.S., G.K., and J.T.C. contributed to data analysis. G.K., J.T.C., and YC.Y. contributed to the Methods section and X.Q., H.B., and S.Y. reviewed the manuscript. JH. S. finalizes the manuscript with input from all authors. All authors have given approval to the final version of the manuscript.

## Acknowledgements

The authors thank Dr. Okju Kim (ATG Lifetech Inc., Seoul, South Korea) for performing the RNA-seq experiments, generating the data, providing critical interpretation, and offering valuable scientific input.

## Conflicts of Interest

All authors are current or former employees of Xellar Ltd. and its subsidiaries.

## Declaration of interests

Competing interests: G.K., J.T.C., YC.Y., X.Q., H.B., S.Y., X.X., and JH.S. are currently employed with and own equity in Xellar Ltd. and its subsidiaries, a company that developed Organ Chip-based model for drug testing and drug discovery. M.B.A is a former employee and declares no competing interests.

## Notes

### Competing Interest Statement

The authors have declared no competing interest.

