## Supplemental Figures 1_3_Table 1 for "A Multiparametric Approach Using a Human Liver Chip for the Early Prediction of Drug-Induced Liver Injury"

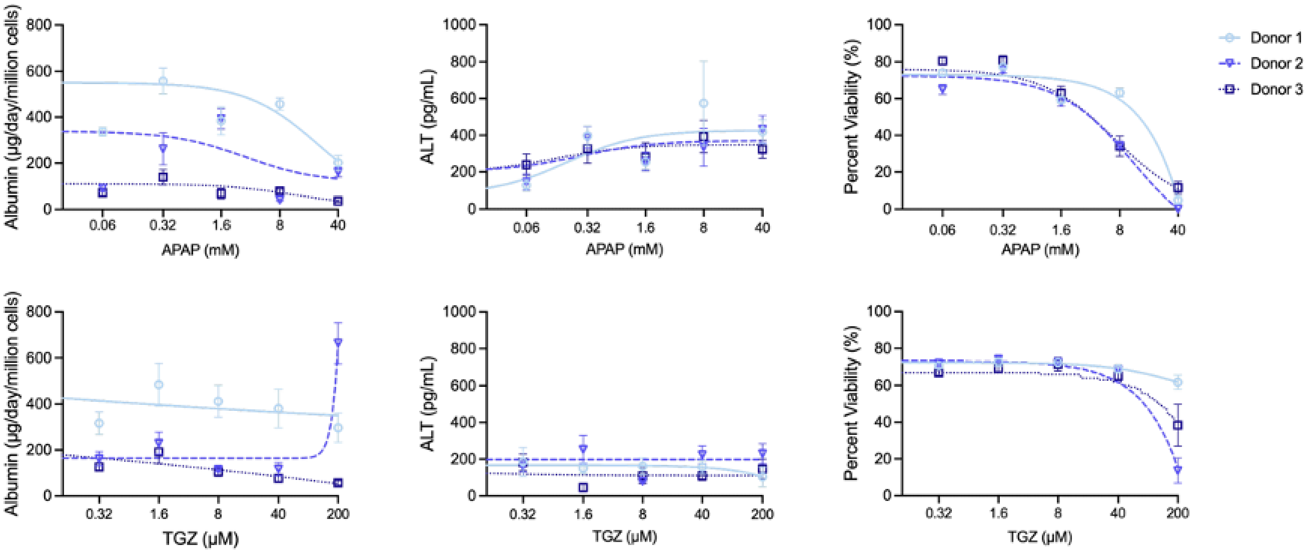


**Supplementary Figure 1: Donor specific responses to APAP and TGZ treatment.**

PHH donors 1-3 were treated with APAP (0.06, 0.32, 1.6, 8, 40 mM) or TGZ (0.06, 0.32, 1.6, 8, 40, 200 µM) for 7 days. ALT release was measured 2 days post-treatment and albumin and viability were measured on Day 7 post-treatment.

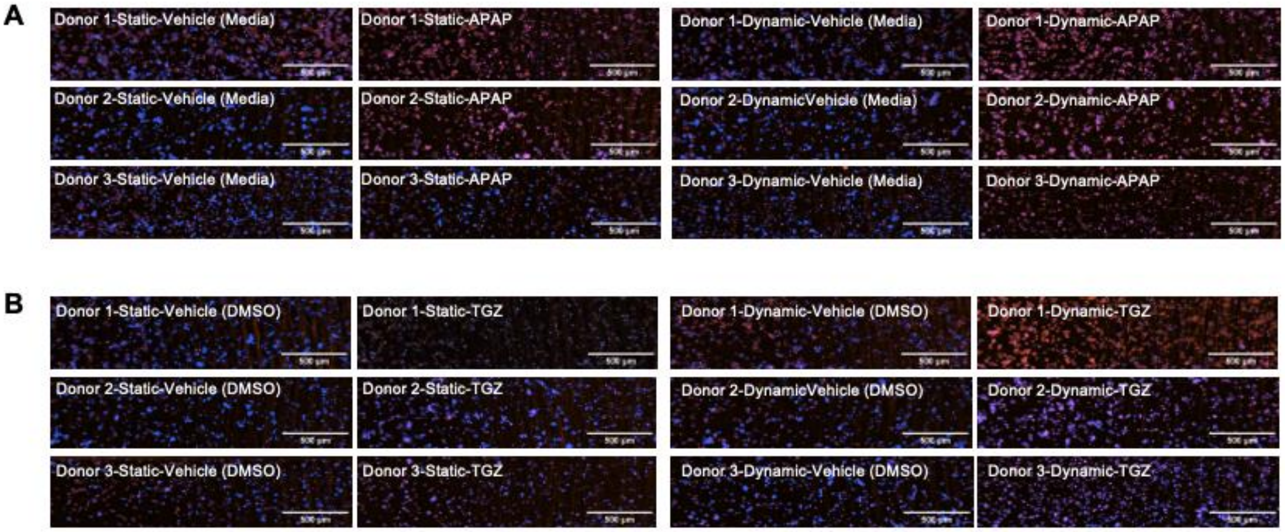


**Supplementary Figure 2: Hepatocellular viability staining.**

PHH donors 1-3 were treated with 0, 8, or 40 mM APAP or 0, 40, or 200 µM TGZ for 7 days under static or dynamic flow conditions. PI/Hoechst immunofluorescent images of donors 1-3 are represented in response to A) APAP or B) TGZ treatment.

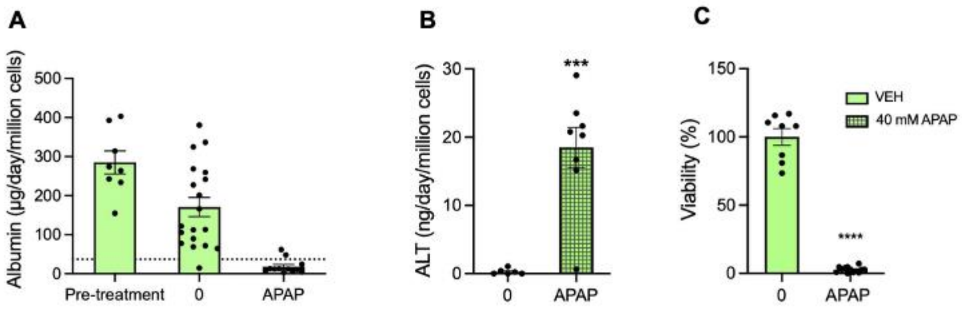


**Supplementary Figure 3: Characterization of the improved OC-Plex 32 DILI model.**

PHH seeded on the improved OC-Plex 32 device were treated with 40 mM APAP for 7 days. **A)** Albumin was measured on Day 7 (pre-treatment) and 14. **B)** ALT was measured on Day 9 and **C)** viability was measured on Day 14. Statistics: Two-way ANOVA, Dunnet’s test, Mean±SEM, *$p<0.05$, **$p<0.005$, ***$p<0.0005$, ****$p<0.0001$.

| Donor # | Sex/Age | Race | BMI | Thaw Viability | Thaw Yield |
| --- | --- | --- | --- | --- | --- |
| 1 | Female 56 | Caucasian | 23.5 | 77 % | $10.1 \times 10^6$ |
| 2 | Female 43 | Caucasian | 18.7 | 90 % | $9.6 \times 10^6$ |
| 3 | Male 42 | Caucasian | 27.0 | 91 % | $9.1 \times 10^6$ |

**Supplementary Table 1: PHH Donor Characteristics.**

Key characteristics of each donor, including sex, age, race, BMI, viability and yield are reported.

**Supplementary Table 2: Transcriptomic analysis of human liver chip following APAP exposure.**

**A)** Drug metabolism and transport genes **B)** endpoint-related transcripts **C)** differentially expressed genes between vehicle- and APAP treated chips **D)** pre-specified gene sets **E)** all significantly enriched gene sets.
