## Supplemental Table 2 for "A Multiparametric Approach Using a Human Liver Chip for the Early Prediction of Drug-Induced Liver Injury"

**Supplementary Table 2A_genes_D14_vs_D0**

| top | group | source_category | gene_symbol | label_in_figure | D0_PHH_TPM | VEH_D14_TPM | log2FC_vehicle_day14_vs_day0_TPM | detection_call_D0 | detection_call_VEH |
| --- | --- | --- | --- | --- | --- | --- | --- | --- | --- |
| DME | Phase I (CYP) | pre-specified panel, drug metabolism and transport class Phase_I_CYP | CYP3A4 | CYP3A4 | 791 | 3087.76 | 1.963 | Robust | Robust |
| DME | Phase I (CYP) | pre-specified panel, drug metabolism and transport class Phase_I_CYP | CYP2B6 | CYP2B6 | 156.5 | 402.65 | 1.358 | Robust | Robust |
| DME | Phase I (CYP) | pre-specified panel, drug metabolism and transport class Phase_I_CYP | CYP2C19 | CYP2C19 | 14.39 | 26.88 | 0.857 | Robust | Robust |
| DME | Phase I (CYP) | pre-specified panel, drug metabolism and transport class Phase_I_CYP | CYP1A2 | CYP1A2 | 1275 | 2284.57 | 0.841 | Robust | Robust |
| DME | Phase I (CYP) | pre-specified panel, drug metabolism and transport class Phase_I_CYP | CYP2C9 | CYP2C9 | 1271 | 1020.07 | -0.317 | Robust | Robust |
| DME | Phase I (CYP) | pre-specified panel, drug metabolism and transport class Phase_I_CYP | CYP2C8 | CYP2C8 | 1479 | 1146.26 | -0.368 | Robust | Robust |
| DME | Phase I (CYP) | pre-specified panel, drug metabolism and transport class Phase_I_CYP | CYP2D6 | CYP2D6 | 739 | 320.73 | -1.202 | Robust | Robust |
| DME | Phase I (CYP) | pre-specified panel, drug metabolism and transport class Phase_I_CYP | CYP2E1 | CYP2E1 | 4540 | 414.39 | -3.451 | Robust | Robust |

| | | | | | | | | | |
|---|---|---|---|---|---|---|---|---|---|
| DME | Phase II | pre-specified panel, drug metabolism and transport class Phase_II | UGT1A1 | UGT1A1 | 159.4 | 198.76 | 0.317 | Robust | Robust |
| DME | Phase II | pre-specified panel, drug metabolism and transport class Phase_II | GSTA1 | GSTA1 | 1234 | 355.14 | -1.794 | Robust | Robust |
| DME | Uptake transporters | pre-specified panel, drug metabolism and transport class Uptake_transporter | SLCO1B1 | OATP1B1 | 246.8 | 287.39 | 0.219 | Robust | Robust |
| DME | Uptake transporters | pre-specified panel, drug metabolism and transport class Uptake_transporter | SLC22A1 | OCT1 | 1195 | 1032.03 | -0.212 | Robust | Robust |
| DME | Uptake transporters | pre-specified panel, drug metabolism and transport class Uptake_transporter | SLCO1B3 | OATP1B3 | 42.91 | 5.6 | -2.733 | Robust | Detected |
| DME | Efflux transporters | pre-specified panel, drug metabolism and transport class Efflux_transporter | ABCB1 | MDR1 / P-gp | 16.66 | 47.99 | 1.472 | Robust | Robust |
| DME | Efflux transporters | pre-specified panel, drug metabolism and transport class Efflux_transporter | ABCG2 | BCRP | 7.94 | 22.01 | 1.364 | Detected | Robust |
| DME | Efflux transporters | pre-specified panel, drug metabolism and transport class Efflux_transporter | ABCC2 | MRP2 | 84.55 | 175.8 | 1.047 | Robust | Robust |
| DME | Efflux transporters | pre-specified panel, drug metabolism and transport class Efflux_transporter | ABCB11 | BSEP | 27.09 | 30.38 | 0.16 | Robust | Robust |

| | | | | | | | | | |
|---|---|---|---|---|---|---|---|---|---|
| MITO | Respiration and biogenesis | pre-specified panel A_Endpoint_Concordance.ATP_viability | ATP5F1B | ATP5F1B | 857.1 | 1895.32 | 1.144 | Robust | Robust |
| MITO | Respiration and biogenesis | pre-specified panel A_Endpoint_Concordance.ATP_viability | UQCRC2 | UQCRC2 | 189.5 | 394.88 | 1.056 | Robust | Robust |
| MITO | Respiration and biogenesis | pre-specified panel A_Endpoint_Concordance.ATP_viability | ATP5F1A | ATP5F1A | 170.6 | 310.34 | 0.859 | Robust | Robust |
| MITO | Respiration and biogenesis | pre-specified panel A_Endpoint_Concordance.ATP_viability | COX4I1 | COX4I1 | 424.1 | 743.66 | 0.809 | Robust | Robust |
| MITO | Respiration and biogenesis | pre-specified panel A_Endpoint_Concordance.ATP_viability | NDUFB8 | NDUFB8 | 104.8 | 181.35 | 0.785 | Robust | Robust |
| MITO | Respiration and biogenesis | pre-specified panel A_Endpoint_Concordance.ATP_viability | TFAM | TFAM | 10.99 | 16.61 | 0.555 | Robust | Robust |
| MITO | Respiration and biogenesis | pre-specified panel A_Endpoint_Concordance.ATP_viability | SDHB | SDHB | 729.5 | 826.77 | 0.18 | Robust | Robust |
| MITO | Respiration and biogenesis | pre-specified panel A_Endpoint_Concordance.ATP_viability | PPARGC1A | PPARGC1A | 31.78 | 11.25 | -1.42 | Robust | Robust |
| MITO | Stress response | pre-specified panel E_Stress_Response.Mitochondrial_stress | LONP1 | LONP1 | 80.74 | 105.11 | 0.377 | Robust | Robust |
| MITO | Stress response | pre-specified panel E_Stress_Response.Mitochondrial_stress | CLPP | CLPP | 101.7 | 114.54 | 0.17 | Robust | Robust |

| | | | | | | | | | |
|---|---|---|---|---|---|---|---|---|---|
| MITO | Stress response | pre-specified panel E_Stress_Response.Mitochondrial_stress | HSPD1 | HSPD1 | 510.8 | 319.6 | -0.675 | Robust | Robust |
| MITO | Stress response | pre-specified panel E_Stress_Response.Mitochondrial_stress | ATF5 | ATF5 | 379.9 | 135.26 | -1.483 | Robust | Robust |
| MITO | Stress response | pre-specified panel E_Stress_Response.Mitochondrial_stress | DDIT4 | DDIT4 | 780.6 | 115.05 | -2.752 | Robust | Robust |
| HEP | Secreted proteins | pre-specified panel B_Hepatocyte_Identity.Secreted_protein | TTR | TTR | 4010 | 6989.09 | 0.801 | Robust | Robust |
| HEP | Secreted proteins | pre-specified panel B_Hepatocyte_Identity.Secreted_protein | APOC3 | APOC3 | 6906 | 8855.68 | 0.359 | Robust | Robust |
| HEP | Secreted proteins | pre-specified panel B_Hepatocyte_Identity.Secreted_protein | APOA2 | APOA2 | 5675 | 6843.1 | 0.27 | Robust | Robust |
| HEP | Secreted proteins | pre-specified panel B_Hepatocyte_Identity.Secreted_protein | APOB | APOB | 621.6 | 703.09 | 0.178 | Robust | Robust |
| HEP | Secreted proteins | pre-specified panel B_Hepatocyte_Identity.Secreted_protein | ALB | ALB | 10595 | 11438.5 | 0.11 | Robust | Robust |
| HEP | Secreted proteins | pre-specified panel B_Hepatocyte_Identity.Secreted_protein | SERPINC1 | SERPINC1 | 3568 | 2953.22 | -0.273 | Robust | Robust |
| HEP | Secreted proteins | pre-specified panel B_Hepatocyte_Identity.Secreted_protein | AHSG | AHSG | 2406 | 1948.36 | -0.304 | Robust | Robust |

| | | | | | | | | | |
|---|---|---|---|---|---|---|---|---|---|
| HEP | Secreted proteins | pre-specified panel B_Hepatocyte_Identity.Secreted_protein | APOA1 | APOA1 | 7890 | 5681 | -0.474 | Robust | Robust |
| HEP | Secreted proteins | pre-specified panel B_Hepatocyte_Identity.Secreted_protein | TF | TF | 590.4 | 367.1 | -0.684 | Robust | Robust |
| HEP | Secreted proteins | pre-specified panel B_Hepatocyte_Identity.Secreted_protein | F2 | F2 | 3207 | 1850.36 | -0.793 | Robust | Robust |
| HEP | Secreted proteins | pre-specified panel B_Hepatocyte_Identity.Secreted_protein | F9 | F9 | 277.5 | 149.54 | -0.887 | Robust | Robust |
| HEP | Secreted proteins | pre-specified panel B_Hepatocyte_Identity.Secreted_protein | HP | HP | 11504 | 5145.78 | -1.16 | Robust | Robust |
| HEP | Secreted proteins | pre-specified panel B_Hepatocyte_Identity.Secreted_protein | HPX | HPX | 8671 | 3470.97 | -1.321 | Robust | Robust |
| HEP | Secreted proteins | pre-specified panel B_Hepatocyte_Identity.Secreted_protein | F7 | F7 | 292.9 | 116.41 | -1.324 | Robust | Robust |
| HEP | Secreted proteins | pre-specified panel B_Hepatocyte_Identity.Secreted_protein | SERPINA1 | SERPINA1 | 6436 | 2350.42 | -1.453 | Robust | Robust |
| HEP | Secreted proteins | pre-specified panel B_Hepatocyte_Identity.Secreted_protein | FGA | FGA | 4489 | 1550.35 | -1.533 | Robust | Robust |
| HEP | Secreted proteins | pre-specified panel B_Hepatocyte_Identity.Secreted_protein | FGB | FGB | 5417 | 1508.95 | -1.843 | Robust | Robust |

| | | | | | | | | | |
|---|---|---|---|---|---|---|---|---|---|
| HEP | Secreted proteins | pre-specified panel B_Hepatocyte_Identity.Secreted_protein | FGG | FGG | 6974 | 1931.7 | -1.852 | Robust | Robust |
| HEP | Urea cycle | pre-specified panel A_Endpoint_Concordance.Urea_cycle | GLUL | GLUL | 119.9 | 216.88 | 0.85 | Robust | Robust |
| HEP | Urea cycle | pre-specified panel A_Endpoint_Concordance.Urea_cycle | ARG1 | ARG1 | 1761 | 1801.28 | 0.032 | Robust | Robust |
| HEP | Urea cycle | pre-specified panel A_Endpoint_Concordance.Urea_cycle | SLC25A15 | SLC25A15 | 108.9 | 87.84 | -0.306 | Robust | Robust |
| HEP | Urea cycle | pre-specified panel A_Endpoint_Concordance.Urea_cycle | ASL | ASL | 579.2 | 424.5 | -0.447 | Robust | Robust |
| HEP | Urea cycle | pre-specified panel A_Endpoint_Concordance.Urea_cycle | CPS1 | CPS1 | 587.6 | 368.43 | -0.672 | Robust | Robust |
| HEP | Urea cycle | pre-specified panel A_Endpoint_Concordance.Urea_cycle | ASS1 | ASS1 | 1192 | 741.18 | -0.685 | Robust | Robust |
| HEP | Urea cycle | pre-specified panel A_Endpoint_Concordance.Urea_cycle | OTC | OTC | 151.8 | 68.22 | -1.142 | Robust | Robust |
| HEP | Urea cycle | pre-specified panel A_Endpoint_Concordance.Urea_cycle | NAGS | NAGS | 147.3 | 44.3 | -1.711 | Robust | Robust |
| HEP | Other metabolic markers | pre-specified panel B_Hepatocyte_Identity.Metabolic_function | G6PC1 | G6PC1 | 307.8 | 301.96 | -0.028 | Robust | Robust |
| HEP | Other metabolic markers | pre-specified panel B_Hepatocyte_Identity.Metabolic_function | ASGR2 | ASGR2 | 2062 | 1251.29 | -0.72 | Robust | Robust |

| | | | | | | | | | |
|---|---|---|---|---|---|---|---|---|---|
| HEP | Other metabolic markers | pre-specified panel B_Hepatocyte_Identity.Metabolic_function | ASGR1 | ASGR1 | 1245 | 689.86 | -0.851 | Robust | Robust |
| HEP | Other metabolic markers | pre-specified panel B_Hepatocyte_Identity.Metabolic_function | TAT | TAT | 1387 | 465.13 | -1.574 | Robust | Robust |
| HEP | Other metabolic markers | pre-specified panel B_Hepatocyte_Identity.Metabolic_function | PCK1 | PCK1 | 1550 | 194.69 | -2.986 | Robust | Robust |

**Supplementary Table 2B_endpoint_genes**

| functional_endpoint | gene | assessed_in_this_study | day0_PHH_TPM | vehicle_day14_TPM | APAP_day14_TPM | detection_call_vehicle | log2FC_APAP_vs_vehicle_shrunken | ci95_low | ci95_high | padj |
| --- | --- | --- | --- | --- | --- | --- | --- | --- | --- | --- |
| Albumin | ALB | TRUE | 10595.1 | 11438.48 | 12048.35 | Robust | 0.037 | -0.2088 | 0.2827 | 0.9212 |
| CYP3A4_activity | CYP3A4 | TRUE | 790.99 | 3087.76 | 1867.23 | Robust | -0.3917 | -1.118 | 0.3347 | 0.2867 |
| CYP3A4_activity | CYP3A5 | TRUE | 216.66 | 726.86 | 546.89 | Robust | -0.2302 | -0.6924 | 0.2321 | 0.5157 |
| CYP3A4_activity | CYB5A | TRUE | 531.67 | 617.53 | 500.05 | Robust | -0.2751 | -0.5339 | -0.0163 | 0.2003 |
| CYP3A4_activity | POR | TRUE | 524.42 | 544.32 | 728.3 | Robust | 0.2336 | -0.1906 | 0.6578 | 0.4916 |
| CYP3A4_activity | NR1I2 | TRUE | 104.54 | 61.08 | 27.38 | Robust | -0.9827 | -1.6854 | -0.28 | 0.01789 |
| CYP3A4_activity | CYP3A7 | TRUE | 17.49 | 54.41 | 39.16 | Robust | -0.2755 | -0.7741 | 0.223 | 0.4305 |
| ATP_viability | ATP5F1B | TRUE | 857.12 | 1895.32 | 1885.69 | Robust | -0.0197 | -0.2834 | 0.2441 | 0.9674 |
| ATP_viability | SDHB | TRUE | 729.53 | 826.77 | 828.42 | Robust | -0.0133 | -0.2376 | 0.211 | 0.9777 |
| ATP_viability | COX4I1 | TRUE | 424.12 | 743.66 | 719.2 | Robust | -0.0522 | -0.2702 | 0.1658 | 0.8702 |
| ATP_viability | UQCRC2 | TRUE | 189.46 | 394.88 | 360.03 | Robust | -0.0622 | -0.4354 | 0.3109 | 0.8745 |
| ATP_viability | ATP5F1A | TRUE | 170.64 | 310.34 | 338.55 | Robust | 0.0767 | -0.1736 | 0.327 | 0.8213 |
| ATP_viability | NDUFB8 | TRUE | 104.83 | 181.35 | 144.57 | Robust | -0.1968 | -0.5997 | 0.2061 | 0.5663 |
| ATP_viability | TFAM | TRUE | 10.99 | 16.61 | 28.43 | Robust | 0.3472 | -0.4067 | 1.1011 | 0.3399 |
| ATP_viability | PPARGC1A | TRUE | 31.78 | 11.25 | 11.4 | Robust | 0.0003 | -0.4519 | 0.4525 | 0.9993 |
| Urea_cycle | ARG1 | TRUE | 1761.4 | 1801.28 | 1158.04 | Robust | -0.4703 | -1.0198 | 0.0791 | 0.1716 |
| Urea_cycle | ASS1 | TRUE | 1192.32 | 741.18 | 751.63 | Robust | 0.002 | -0.2635 | 0.2674 | 0.9998 |
| Urea_cycle | ASL | TRUE | 579.16 | 424.5 | 263.8 | Robust | -0.3782 | -1.0708 | 0.3144 | 0.3111 |
| Urea_cycle | CPS1 | TRUE | 587.57 | 368.43 | 202.11 | Robust | -0.1933 | -0.8076 | 0.421 | 0.4734 |
| Urea_cycle | GLUL | TRUE | 119.92 | 216.88 | 215.31 | Robust | -0.0171 | -0.3518 | 0.3176 | 0.9772 |
| Urea_cycle | SLC25A15 | TRUE | 108.86 | 87.84 | 74.88 | Robust | -0.0723 | -0.4893 | 0.3447 | 0.8427 |
| Urea_cycle | OTC | TRUE | 151.75 | 68.22 | 32.54 | Robust | -0.4603 | -1.7026 | 0.782 | 0.2345 |

| | | | | | | | | | | |
|---|---|---|---|---|---|---|---|---|---|---|
| Urea_cycle | NAGS | TRUE | 147.34 | 44.3 | 45.64 | Robust | 0.0082 | -0.3798 | 0.3961 | 0.9889 |
| ALT | GPT | TRUE | 609.56 | 166.04 | 90.01 | Robust | -0.2587 | -0.992 | 0.4747 | 0.3835 |
| ALT | GPT2 | TRUE | 102.45 | 71.76 | 66.06 | Robust | -0.0568 | -0.4241 | 0.3105 | 0.8876 |
| Cell_death | BAX | TRUE | 71.18 | 65.32 | 104.03 | Robust | 0.2908 | -0.3453 | 0.9268 | 0.4102 |
| Cell_death | HMGB1 | TRUE | 45.29 | 38.27 | 31.42 | Robust | -0.2444 | -0.5227 | 0.0339 | 0.329 |
| Cell_death | CASP3 | TRUE | 16.53 | 30.57 | 59.69 | Robust | 0.5499 | -0.3886 | 1.4884 | 0.1957 |
| Cell_death | MLKL | TRUE | 4.04 | 9.77 | 14.95 | Detected | 0.0841 | -0.3871 | 0.5554 | 0.7311 |
| Cell_death | CASP8 | TRUE | 6.43 | 9.68 | 5.19 | Detected | -0.0409 | -0.5075 | 0.4256 | 0.7791 |
| Cell_death | CASP9 | TRUE | 11.89 | 9.22 | 7.55 | Detected | -0.0141 | -0.4709 | 0.4426 | 0.9408 |
| Cell_death | RIPK3 | TRUE | 0.27 | 4.28 | 1.73 | Detected | -0.0172 | -0.4828 | 0.4485 | 0.8385 |
| Cell_death | BCL2 | TRUE | 0.12 | 0.18 | 0.17 | Below detection | -0.0012 | -0.4655 | 0.4632 | 0.9909 |
| Canaliculi_transport | SLC10A1 | FALSE | 415.5 | 430.73 | 184.13 | Robust | -0.1733 | -0.7882 | 0.4415 | 0.3883 |
| Canaliculi_transport | SLCO1B1 | FALSE | 246.77 | 287.39 | 231.02 | Robust | -0.0764 | -0.5138 | 0.361 | 0.8095 |
| Canaliculi_transport | ABCC2 | FALSE | 84.55 | 175.8 | 139.3 | Robust | -0.166 | -0.5953 | 0.2633 | 0.6326 |
| Canaliculi_transport | ABCC3 | FALSE | 144.33 | 135.98 | 136.92 | Robust | -0.0077 | -0.293 | 0.2775 | 0.9892 |
| Canaliculi_transport | RAB11A | FALSE | 43.72 | 84.97 | 94.41 | Robust | 0.0948 | -0.1668 | 0.3564 | 0.7779 |
| Canaliculi_transport | ABCB1 | FALSE | 16.66 | 47.99 | 67.53 | Robust | 0.2331 | -0.2653 | 0.7314 | 0.5103 |
| Canaliculi_transport | ABCB11 | FALSE | 27.09 | 30.38 | 9.04 | Robust | -0.0835 | -0.5835 | 0.4165 | 0.4775 |
| Canaliculi_transport | TJP1 | FALSE | 13.38 | 25.05 | 17.02 | Robust | -0.3134 | -0.89 | 0.2631 | 0.3764 |
| Canaliculi_transport | MYO5B | FALSE | 8.27 | 21.77 | 15.48 | Robust | -0.0876 | -0.553 | 0.3778 | 0.7397 |
| Canaliculi_transport | SLCO1B3 | FALSE | 42.91 | 5.6 | 6.64 | Detected | 0.0093 | -0.4482 | 0.4668 | 0.9645 |

| | | | | | | | | | | |
| --- | --- | --- | --- | --- | --- | --- | --- | --- | --- | --- |
| Canaliculi_transport | ABCC4 | FALSE | 1.55 | 3.79 | 2.5 | Detected | -0.0248 | -0.486 | 0.4364 | 0.8698 |
| LDH | LDHA | FALSE | 751.71 | 846.32 | 888.76 | Robust | 0.0329 | -0.2223 | 0.2881 | 0.9345 |
| LDH | LDHB | FALSE | 4.82 | 15.35 | 89.32 | Robust | 2.2787 | 1.1689 | 3.3886 | 0.00028 |

**Supplementary Table 2C_APAP_vs_vehicle**

| gene_id | gene_name | baseMean | log2FC_shrunken | ci95_low | ci95_high | padj | direction_stable_across_normalizations | APAP_chips_same_direction_of_4 |
| --- | --- | --- | --- | --- | --- | --- | --- | --- |
| ENSG00000124302.13 | CHST8 | 54.965 | 10.2082 | 3.6962 | 16.7202 | 2.41E-05 | TRUE | 4 |
| ENSG00000077782.23 | FGFR1 | 54.917 | 10.1436 | 3.5222 | 16.7649 | 6.56E-05 | TRUE | 4 |
| ENSG00000005381.9 | MPO | 27.395 | 9.3397 | 3.5968 | 15.0826 | 1.85E-07 | TRUE | 4 |
| ENSG00000197380.11 | DACT3 | 31.896 | 8.9909 | 2.1774 | 15.8044 | 0.001871 | TRUE | 4 |
| ENSG00000135842.17 | NIBAN1 | 24.078 | 8.8929 | 2.8295 | 14.9564 | 7.08E-05 | TRUE | 4 |
| ENSG00000111981.5 | ULBP1 | 24.396 | 8.5125 | 1.7756 | 15.2494 | 0.003128 | TRUE | 4 |
| ENSG00000163993.7 | S100P | 599.601 | 8.3876 | 6.9662 | 9.809 | 7.07E-28 | TRUE | 4 |
| ENSG00000110680.14 | CALCA | 419.87 | 8.2411 | 6.3934 | 10.0888 | 6.59E-16 | TRUE | 4 |
| ENSG00000131459.13 | GFPT2 | 62.153 | 8.1942 | 4.4724 | 11.916 | 1.91E-05 | TRUE | 4 |
| ENSG00000164379.7 | FOXQ1 | 16.354 | 7.9792 | 1.6809 | 14.2775 | 0.002301 | TRUE | 4 |
| ENSG00000105290.14 | APLP1 | 46.128 | 7.8623 | 4.5111 | 11.2134 | 3.13E-06 | TRUE | 4 |
| ENSG00000173110.8 | HSPA6 | 461.052 | 7.5915 | 4.2351 | 10.948 | 3.55E-05 | TRUE | 4 |
| ENSG00000065911.13 | MTHFD2 | 188.018 | 6.1721 | 3.9135 | 8.4306 | 6.37E-07 | TRUE | 4 |
| ENSG00000140807.7 | NKD1 | 20.788 | 6.1507 | 1.8969 | 10.4044 | 0.005007 | TRUE | 4 |
| ENSG00000166670.10 | MMP10 | 66.27 | 6.0386 | 3.4468 | 8.6305 | 3.27E-05 | TRUE | 4 |
| ENSG00000128567.17 | PODXL | 55.95 | 5.9251 | 3.8312 | 8.019 | 3.82E-07 | TRUE | 4 |
| ENSG00000125266.8 | EFNB2 | 32.207 | 5.8167 | 2.881 | 8.7525 | 0.000625 | TRUE | 4 |
| ENSG00000137571.11 | SLCO5A1 | 56.404 | 5.7778 | 1.736 | 9.8196 | 0.007121 | TRUE | 3 |

| | | | | | | | | |
|---|---|---|---|---|---|---|---|---|
| ENSG00000146674.16 | IGFBP3 | 240.267 | 5.4216 | 3.8211 | 7.0221 | 1.42E-09 | TRUE | 4 |
| ENSG00000116260.17 | QSOX1 | 337.188 | 5.1809 | 3.814 | 6.5479 | 1.1E-11 | TRUE | 4 |
| ENSG00000104369.5 | JPH1 | 19.5 | 4.803 | 1.4152 | 8.1908 | 0.01165 | TRUE | 4 |
| ENSG00000175264.8 | CHST1 | 81.217 | 4.7886 | 0.9123 | 8.665 | 0.015 | TRUE | 4 |
| ENSG00000128591.17 | FLNC | 239.69 | 4.7614 | 2.9293 | 6.5935 | 2.34E-06 | TRUE | 4 |
| ENSG00000070669.17 | ASNS | 1401.246 | 4.6577 | 3.6093 | 5.7061 | 6.59E-16 | TRUE | 4 |
| ENSG00000128965.13 | CHAC1 | 933.904 | 4.4815 | 3.1989 | 5.7641 | 4.37E-10 | TRUE | 4 |
| ENSG00000107731.12 | UNC5B | 310.368 | 4.4233 | 2.5196 | 6.3269 | 2.82E-05 | TRUE | 4 |
| ENSG00000176845.13 | METRNL | 35.819 | 4.3833 | 0.3439 | 8.4228 | 0.02621 | TRUE | 4 |
| ENSG00000188613.7 | NANOS1 | 91.072 | 4.3787 | 2.4121 | 6.3454 | 6.56E-05 | TRUE | 4 |
| ENSG00000007944.16 | MYLIP | 144.394 | 4.3694 | 2.8388 | 5.9001 | 2.43E-07 | TRUE | 4 |
| ENSG00000204388.7 | HSPA1B | 547.273 | 4.2566 | 3.2567 | 5.2566 | 9.11E-15 | TRUE | 4 |
| ENSG00000213626.13 | LBH | 191.298 | 4.2241 | 1.7849 | 6.6633 | 0.001752 | TRUE | 4 |
| ENSG00000168785.8 | TSPAN5 | 150.282 | 4.1825 | 1.8207 | 6.5443 | 0.001413 | TRUE | 4 |
| ENSG00000133134.12 | BEX2 | 199.428 | 4.1763 | 2.7132 | 5.6393 | 2.43E-07 | TRUE | 4 |
| ENSG00000113070.8 | HBEGF | 327.834 | 4.1429 | 2.7269 | 5.5589 | 1.62E-07 | TRUE | 4 |
| ENSG00000109089.7 | CDR2L | 89.469 | 4.0381 | 0.8325 | 7.2436 | 0.01541 | TRUE | 4 |
| ENSG00000175868.14 | CALCB | 107.566 | 4.0009 | 2.164 | 5.8377 | 9.89E-05 | TRUE | 4 |
| ENSG00000054967.13 | RELT | 90.515 | 3.9604 | 1.4548 | 6.466 | 0.003899 | TRUE | 4 |
| ENSG00000164611.13 | PTTG1 | 133.999 | 3.9549 | 1.9461 | 5.9637 | 0.000438 | TRUE | 4 |
| ENSG00000084710.14 | EFR3B | 56.641 | 3.9369 | -0.0549 | 7.9288 | 0.03226 | TRUE | 4 |
| ENSG00000182379.10 | NXPH4 | 34.055 | 3.8274 | -0.8531 | 8.508 | 0.04633 | TRUE | 3 |

| | | | | | | | | |
|---|---|---|---|---|---|---|---|---|
| ENSG00000130294.18 | KIF1A | 170.884 | 3.818 | 1.3256 | 6.3104 | 0.004923 | TRUE | 4 |
| ENSG00000133958.14 | UNC79 | 35.424 | 3.7835 | 1.5497 | 6.0173 | 0.002414 | TRUE | 4 |
| ENSG00000131711.15 | MAP1B | 148.504 | 3.7762 | 1.9261 | 5.6263 | 0.000269 | TRUE | 4 |
| ENSG00000105427.10 | CNFN | 41.384 | 3.7559 | 1.1194 | 6.3923 | 0.008654 | TRUE | 4 |
| ENSG00000160211.20 | G6PD | 283.958 | 3.5538 | 2.3534 | 4.7542 | 1.18E-07 | TRUE | 4 |
| ENSG00000100292.18 | HMOX1 | 1475.083 | 3.5243 | 2.4618 | 4.5868 | 3.14E-09 | TRUE | 4 |
| ENSG00000136826.16 | KLF4 | 189.157 | 3.5127 | 2.0311 | 4.9943 | 2.07E-05 | TRUE | 4 |
| ENSG00000163947.12 | ARHGEF3 | 46.107 | 3.4911 | 0.3964 | 6.5857 | 0.02549 | TRUE | 4 |
| ENSG00000148926.10 | ADM | 1083.654 | 3.4854 | 2.3989 | 4.5719 | 1.07E-08 | TRUE | 4 |
| ENSG00000158158.12 | CNNM4 | 620.277 | 3.4061 | 2.097 | 4.7152 | 2.47E-06 | TRUE | 4 |
| ENSG00000162174.12 | ASRGL1 | 85.137 | 3.4012 | 1.0366 | 5.7658 | 0.008188 | TRUE | 4 |
| ENSG00000116741.8 | RGS2 | 219.618 | 3.3935 | 2.2284 | 4.5586 | 1.65E-07 | TRUE | 4 |
| ENSG00000125657.5 | TNFSF9 | 58.899 | 3.3022 | 0.5977 | 6.0067 | 0.01983 | TRUE | 4 |
| ENSG00000141582.15 | CBX4 | 562.973 | 3.1889 | 2.0198 | 4.3579 | 7.37E-07 | TRUE | 4 |
| ENSG00000105697.9 | HAMP | 328.898 | 3.1527 | 1.69 | 4.6153 | 0.000124 | TRUE | 4 |
| ENSG00000138166.6 | DUSP5 | 806.582 | 3.1394 | 2.2145 | 4.0643 | 1.42E-09 | TRUE | 4 |
| ENSG00000257704.4 | INAFM1 | 94.375 | 3.1267 | 1.6234 | 4.63 | 0.00022 | TRUE | 4 |
| ENSG00000026508.21 | CD44 | 389.048 | 3.1039 | 1.8296 | 4.3782 | 1.24E-05 | TRUE | 4 |
| ENSG00000158296.14 | SLC13A3 | 76.675 | 3.0839 | 0.2481 | 5.9197 | 0.0294 | TRUE | 4 |
| ENSG00000129355.7 | CDKN2D | 200.205 | 3.055 | 1.6424 | 4.4675 | 0.000119 | TRUE | 4 |
| ENSG00000138646.9 | HERC5 | 94.057 | 3.0123 | 1.2935 | 4.731 | 0.001724 | TRUE | 4 |
| ENSG00000102760.13 | RGCC | 104.644 | 3.01 | 1.4673 | 4.5528 | 0.000541 | TRUE | 4 |

| | | | | | | | | |
|---|---|---|---|---|---|---|---|---|
| ENSG00000113739.11 | STC2 | 243.417 | 2.8766 | 0.9658 | 4.7875 | 0.006354 | TRUE | 4 |
| ENSG00000181264.9 | TLCD5 | 88.889 | 2.876 | 1.1913 | 4.5606 | 0.002309 | TRUE | 4 |
| ENSG00000159216.20 | RUNX1 | 54.456 | 2.8746 | 1.0454 | 4.7039 | 0.004744 | TRUE | 4 |
| ENSG00000175602.4 | CCDC85B | 446.585 | 2.8523 | 1.8537 | 3.8509 | 2.47E-07 | TRUE | 4 |
| ENSG00000205362.11 | MT1A | 755.845 | 2.8508 | 1.8079 | 3.8937 | 7.11E-07 | TRUE | 4 |
| ENSG00000158406.6 | H4C8 | 124.739 | 2.8408 | 1.5127 | 4.1689 | 0.000145 | TRUE | 4 |
| ENSG00000149591.17 | TAGLN | 81.636 | 2.8263 | 0.8098 | 4.8428 | 0.01049 | TRUE | 4 |
| ENSG00000204389.11 | HSPA1A | 1444.359 | 2.8059 | 2.0936 | 3.5183 | 1.69E-12 | TRUE | 4 |
| ENSG00000175197.13 | DDIT3 | 1098.108 | 2.7912 | 1.7845 | 3.7979 | 4.92E-07 | TRUE | 4 |
| ENSG00000007516.15 | BAIAP3 | 125.531 | 2.7675 | 1.0716 | 4.4633 | 0.003427 | TRUE | 4 |
| ENSG00000092621.13 | PHGDH | 950.283 | 2.7404 | 1.9286 | 3.5521 | 1.51E-09 | TRUE | 4 |
| ENSG00000175567.12 | UCP2 | 124.634 | 2.7217 | 0.178 | 5.2654 | 0.0322 | TRUE | 3 |
| ENSG00000140968.12 | IRF8 | 76.852 | 2.7177 | 0.7888 | 4.6466 | 0.01037 | TRUE | 4 |
| ENSG00000131370.16 | SH3BP5 | 63.495 | 2.6827 | 1.0052 | 4.3601 | 0.004155 | TRUE | 4 |
| ENSG00000151012.13 | SLC7A11 | 116.429 | 2.6757 | 0.3346 | 5.0167 | 0.02689 | TRUE | 4 |
| ENSG00000154429.11 | CCSAP | 99.113 | 2.6376 | 1.17 | 4.1052 | 0.001444 | TRUE | 4 |
| ENSG00000102409.10 | BEX4 | 52.109 | 2.6125 | 0.2717 | 4.9534 | 0.02897 | TRUE | 4 |
| ENSG00000168209.6 | DDIT4 | 2382.92 | 2.5694 | 1.6877 | 3.4511 | 1.74E-07 | TRUE | 4 |
| ENSG00000271303.2 | SRXN1 | 564.879 | 2.5677 | 1.7887 | 3.3467 | 3.76E-09 | TRUE | 4 |
| ENSG00000166592.13 | RRAD | 833.244 | 2.5355 | 1.0864 | 3.9845 | 0.001922 | TRUE | 4 |
| ENSG00000162772.18 | ATF3 | 2641.173 | 2.5339 | 1.6011 | 3.4667 | 8.5E-07 | TRUE | 4 |
| ENSG00000154553.17 | PDLIM3 | 197.815 | 2.5331 | 1.2334 | 3.8329 | 0.000578 | TRUE | 4 |

| | | | | | | | | |
|---|---|---|---|---|---|---|---|---|
| ENSG00000115828.17 | QPCT | 98.905 | 2.5085 | 0.2959 | 4.7211 | 0.02856 | TRUE | 4 |
| ENSG00000131389.18 | SLC6A6 | 116.229 | 2.4844 | 0.4457 | 4.523 | 0.02222 | TRUE | 4 |
| ENSG00000115902.11 | SLC1A4 | 461.647 | 2.4683 | 1.4358 | 3.5008 | 1.93E-05 | TRUE | 4 |
| ENSG00000151835.17 | SACS | 161.792 | 2.464 | 1.2155 | 3.7125 | 0.000484 | TRUE | 4 |
| ENSG00000125968.10 | ID1 | 340.592 | 2.4414 | 1.5789 | 3.3039 | 2.95E-07 | TRUE | 4 |
| ENSG00000173926.6 | MARCHF3 | 150.321 | 2.4206 | 0.1053 | 4.7359 | 0.03581 | TRUE | 3 |
| ENSG00000117632.23 | STMN1 | 140.602 | 2.3897 | 0.698 | 4.0813 | 0.01064 | TRUE | 4 |
| ENSG00000047644.20 | WWC3 | 131.98 | 2.3765 | 1.2175 | 3.5355 | 0.000288 | TRUE | 4 |
| ENSG00000148346.12 | LCN2 | 77.51 | 2.3531 | 0.4519 | 4.2544 | 0.02165 | TRUE | 4 |
| ENSG00000099875.16 | MKNK2 | 1172.11 | 2.3113 | 1.4091 | 3.2135 | 4.11E-06 | TRUE | 4 |
| ENSG00000108551.5 | RASD1 | 1824.402 | 2.303 | 1.52 | 3.086 | 1.62E-07 | TRUE | 4 |
| ENSG00000111716.14 | LDHB | 257.306 | 2.2787 | 1.1689 | 3.3886 | 0.000283 | TRUE | 4 |
| ENSG00000147883.12 | CDKN2B | 436.961 | 2.2769 | 1.1468 | 3.4071 | 0.000376 | TRUE | 4 |
| ENSG00000130449.6 | ZSWIM6 | 152.996 | 2.2698 | 1.0966 | 3.443 | 0.000657 | TRUE | 4 |
| ENSG00000186352.9 | ANKRD37 | 129.364 | 2.2625 | 0.5109 | 4.0142 | 0.01807 | TRUE | 4 |
| ENSG00000165195.16 | PIGA | 127.357 | 2.2432 | 0.4567 | 4.0297 | 0.02057 | TRUE | 4 |
| ENSG00000163132.8 | MSX1 | 125.947 | 2.2403 | 0.3154 | 4.1651 | 0.02736 | TRUE | 3 |
| ENSG00000135185.12 | TMEM243 | 222.47 | 2.2091 | 0.7975 | 3.6207 | 0.005192 | TRUE | 4 |
| ENSG00000130766.5 | SESN2 | 952.533 | 2.1921 | 1.1139 | 3.2704 | 0.000331 | TRUE | 4 |
| ENSG00000197019.5 | SERTAD1 | 662.128 | 2.187 | 1.2735 | 3.1004 | 1.91E-05 | TRUE | 4 |
| ENSG00000090020.11 | SLC9A1 | 118.054 | 2.1612 | 0.2184 | 4.104 | 0.03201 | TRUE | 4 |
| ENSG00000132002.10 | DNAJB1 | 3368.716 | 2.1376 | 1.3459 | 2.9292 | 1.09E-06 | TRUE | 4 |

| | | | | | | | | |
|---|---|---|---|---|---|---|---|---|
| ENSG00000116514.17 | RNF19B | 190.923 | 2.1021 | 0.4415 | 3.7627 | 0.02057 | TRUE | 4 |
| ENSG00000106366.9 | SERPINE1 | 7739.576 | 2.0556 | 1.1521 | 2.959 | 0.000055 | TRUE | 4 |
| ENSG00000099860.10 | GADD45B | 1370.092 | 2.033 | 1.2103 | 2.8557 | 1.04E-05 | TRUE | 4 |
| ENSG00000105711.14 | SCN1B | 50.538 | 2.0059 | 0.0542 | 3.9575 | 0.04144 | TRUE | 4 |
| ENSG00000173846.14 | PLK3 | 117.649 | 1.9821 | 0.9298 | 3.0343 | 0.000938 | TRUE | 4 |
| ENSG00000175130.7 | MARCKSL1 | 526.653 | 1.9733 | 1.0372 | 2.9093 | 0.000206 | TRUE | 4 |
| ENSG00000154277.13 | UCHL1 | 803.224 | 1.953 | 0.9967 | 2.9092 | 0.000331 | TRUE | 4 |
| ENSG00000081181.8 | ARG2 | 210.485 | 1.9432 | 0.8773 | 3.0092 | 0.001379 | TRUE | 4 |
| ENSG00000110721.12 | CHKA | 394.203 | 1.9236 | 0.7431 | 3.1041 | 0.004016 | TRUE | 4 |
| ENSG00000079156.17 | OSBPL6 | 216.838 | 1.9156 | 0.7471 | 3.084 | 0.003826 | TRUE | 4 |
| ENSG00000109846.9 | CRYAB | 679.561 | 1.9041 | 0.818 | 2.9901 | 0.002118 | TRUE | 4 |
| ENSG00000198832.11 | SELENOM | 151.468 | 1.9021 | 0.2405 | 3.5637 | 0.0307 | TRUE | 4 |
| ENSG00000102109.9 | PCSK1N | 105.12 | 1.8963 | 0.6981 | 3.0946 | 0.005007 | TRUE | 4 |
| ENSG00000242265.6 | PEG10 | 277.111 | 1.884 | 0.4934 | 3.2746 | 0.01544 | TRUE | 4 |
| ENSG00000188042.8 | ARL4C | 149.501 | 1.8837 | 0.1523 | 3.6152 | 0.03581 | TRUE | 4 |
| ENSG00000110925.7 | CSRNP2 | 410.117 | 1.8742 | 0.6349 | 3.1134 | 0.007381 | TRUE | 4 |
| ENSG00000162783.11 | IER5 | 722.863 | 1.868 | 0.8326 | 2.9035 | 0.001618 | TRUE | 4 |
| ENSG00000087074.9 | PPP1R15A | 930.867 | 1.8442 | 0.8778 | 2.8105 | 0.000862 | TRUE | 4 |
| ENSG00000133687.16 | TMTC1 | 146.321 | 1.8229 | 0.5867 | 3.0591 | 0.008768 | TRUE | 4 |
| ENSG00000078018.22 | MAP2 | 551.243 | 1.7593 | 0.6092 | 2.9093 | 0.007059 | TRUE | 4 |
| ENSG00000138678.11 | GPAT3 | 289.84 | 1.755 | 0.9162 | 2.5938 | 0.000238 | TRUE | 4 |
| ENSG00000117318.9 | ID3 | 165.588 | 1.737 | 0.6151 | 2.8588 | 0.006212 | TRUE | 4 |

| | | | | | | | | |
|---|---|---|---|---|---|---|---|---|
| ENSG00000131981.16 | LGALS3 | 225.718 | 1.7306 | 0.3419 | 3.1193 | 0.02362 | TRUE | 4 |
| ENSG00000135919.14 | SERPINE2 | 179.753 | 1.7092 | 0.7079 | 2.7105 | 0.0028 | TRUE | 4 |
| ENSG00000140332.18 | TLE3 | 97.258 | 1.693 | 0.4196 | 2.9664 | 0.01774 | TRUE | 4 |
| ENSG00000166173.11 | LARP6 | 1050.656 | 1.6741 | 0.2562 | 3.0919 | 0.0294 | TRUE | 4 |
| ENSG00000131788.16 | PIAS3 | 159.883 | 1.6567 | 0.1406 | 3.1728 | 0.03717 | TRUE | 4 |
| ENSG00000067225.21 | PKM | 1521.951 | 1.6513 | 0.7095 | 2.5931 | 0.002204 | TRUE | 4 |
| ENSG00000171159.5 | BBLN | 716.991 | 1.6492 | 0.7419 | 2.5565 | 0.001562 | TRUE | 4 |
| ENSG00000130513.7 | GDF15 | 4509.611 | 1.6286 | 0.749 | 2.5081 | 0.001272 | TRUE | 4 |
| ENSG00000197948.11 | FCHSD1 | 84.037 | 1.613 | 0.2403 | 2.9857 | 0.03003 | TRUE | 4 |
| ENSG00000225663.8 | MCRIP1 | 551.36 | 1.6061 | 0.8273 | 2.3849 | 0.000298 | TRUE | 4 |
| ENSG00000183696.14 | UPP1 | 357.609 | 1.6011 | 0.9283 | 2.2738 | 2.38E-05 | TRUE | 4 |
| ENSG00000145777.15 | TSLP | 88.347 | 1.6007 | 0.5254 | 2.676 | 0.008654 | TRUE | 4 |
| ENSG00000198168.9 | SVIP | 212.901 | 1.6 | 0.3594 | 2.8407 | 0.02085 | TRUE | 4 |
| ENSG00000198855.7 | FICD | 340.154 | 1.5929 | 0.4752 | 2.7107 | 0.01213 | TRUE | 4 |
| ENSG00000185950.9 | IRS2 | 454.714 | 1.5804 | 0.0806 | 3.0802 | 0.0425 | TRUE | 4 |
| ENSG00000204334.8 | ERICH2 | 187.127 | 1.5633 | 0.3046 | 2.822 | 0.02508 | TRUE | 4 |
| ENSG00000104419.17 | NDRG1 | 547.579 | 1.5359 | 0.1982 | 2.8736 | 0.03278 | TRUE | 3 |
| ENSG00000167995.17 | BEST1 | 122.898 | 1.5276 | 0.3527 | 2.7025 | 0.02057 | TRUE | 4 |
| ENSG00000006704.11 | GTF2IRD1 | 209.096 | 1.5259 | 0.3976 | 2.6541 | 0.01696 | TRUE | 4 |
| ENSG00000155304.6 | HSPA13 | 343.717 | 1.5228 | 0.3773 | 2.6682 | 0.01844 | TRUE | 4 |
| ENSG00000154640.15 | BTG3 | 395.527 | 1.5175 | 0.5497 | 2.4853 | 0.006103 | TRUE | 4 |
| ENSG00000023909.10 | GCLM | 2549.145 | 1.5135 | 0.8008 | 2.2261 | 0.000205 | TRUE | 4 |

| | | | | | | | | |
|---|---|---|---|---|---|---|---|---|
| ENSG00000162734.13 | PEA15 | 860.883 | 1.5011 | 0.505 | 2.4971 | 0.008575 | TRUE | 4 |
| ENSG00000070087.15 | PFN2 | 433.401 | 1.4974 | 0.6639 | 2.3309 | 0.001773 | TRUE | 4 |
| ENSG00000112033.14 | PPARD | 411.19 | 1.4954 | 0.5502 | 2.4407 | 0.005608 | TRUE | 4 |
| ENSG00000118523.6 | CCN2 | 465.227 | 1.4835 | 0.7247 | 2.2424 | 0.00066 | TRUE | 4 |
| ENSG00000132004.13 | FBXW9 | 133.461 | 1.479 | 0.2013 | 2.7567 | 0.03263 | TRUE | 4 |
| ENSG00000184678.11 | H2BC21 | 662.479 | 1.4694 | 0.6222 | 2.3166 | 0.002518 | TRUE | 4 |
| ENSG00000185507.21 | IRF7 | 947.735 | 1.4663 | 0.8553 | 2.0773 | 2.08E-05 | TRUE | 4 |
| ENSG00000253368.5 | TRNP1 | 994.118 | 1.4623 | 0.6045 | 2.3201 | 0.003128 | TRUE | 4 |
| ENSG00000163818.20 | LZTFL1 | 148.64 | 1.4581 | 0.154 | 2.7623 | 0.03695 | TRUE | 4 |
| ENSG00000188486.4 | H2AX | 224.585 | 1.4536 | 0.1896 | 2.7175 | 0.03353 | TRUE | 4 |
| ENSG00000138061.13 | CYP1B1 | 537.624 | 1.4513 | 0.0248 | 2.8778 | 0.04913 | TRUE | 4 |
| ENSG00000244405.8 | ETV5 | 149.214 | 1.4334 | 0.4429 | 2.4239 | 0.01131 | TRUE | 4 |
| ENSG00000171574.19 | ZNF584 | 202.757 | 1.4286 | 0.3867 | 2.4705 | 0.01614 | TRUE | 4 |
| ENSG00000166750.10 | SLFN5 | 255.73 | 1.4239 | 0.2954 | 2.5525 | 0.02451 | TRUE | 4 |
| ENSG00000095739.11 | BAMBI | 686.572 | 1.4118 | 0.4762 | 2.3474 | 0.008431 | TRUE | 4 |
| ENSG00000170037.14 | CNTROB | 139.805 | 1.4059 | 0.1303 | 2.6815 | 0.03957 | TRUE | 4 |
| ENSG00000204256.15 | BRD2 | 1844.965 | 1.3979 | 0.5328 | 2.263 | 0.004922 | TRUE | 4 |
| ENSG00000137070.19 | IL11RA | 241.334 | 1.3842 | 0.202 | 2.5665 | 0.03272 | TRUE | 4 |
| ENSG00000111371.16 | SLC38A1 | 1027.961 | 1.3784 | 0.6705 | 2.0863 | 0.000737 | TRUE | 4 |
| ENSG00000137309.21 | HMGA1 | 578.161 | 1.3771 | 0.6677 | 2.0865 | 0.000751 | TRUE | 4 |
| ENSG00000204520.14 | MICA | 641.606 | 1.3485 | 0.0664 | 2.6306 | 0.04633 | TRUE | 4 |
| ENSG00000196937.12 | FAM3C | 506.53 | 1.3436 | 0.6389 | 2.0483 | 0.000938 | TRUE | 4 |

| | | | | | | | | |
|---|---|---|---|---|---|---|---|---|
| ENSG00000153132.13 | CLGN | 206.246 | 1.324 | 0.5463 | 2.1017 | 0.003123 | TRUE | 4 |
| ENSG00000115419.14 | GLS | 552.794 | 1.3203 | 0.3671 | 2.2735 | 0.01586 | TRUE | 4 |
| ENSG00000198853.12 | RUSC2 | 407.802 | 1.3189 | 0.3082 | 2.3296 | 0.02221 | TRUE | 4 |
| ENSG00000164088.18 | PPM1M | 120.239 | 1.3093 | 0.3056 | 2.3131 | 0.02191 | TRUE | 4 |
| ENSG00000160888.8 | IER2 | 872.262 | 1.3072 | 0.4409 | 2.1735 | 0.008709 | TRUE | 4 |
| ENSG00000198055.11 | GRK6 | 402.408 | 1.3003 | 0.374 | 2.2266 | 0.01487 | TRUE | 4 |
| ENSG00000167106.12 | EEIG1 | 1353.498 | 1.286 | 0.1927 | 2.3792 | 0.03393 | TRUE | 3 |
| ENSG00000135069.14 | PSAT1 | 2493.549 | 1.2762 | 0.7567 | 1.7957 | 1.72E-05 | TRUE | 4 |
| ENSG00000198431.18 | TXNRD1 | 5362.534 | 1.2564 | 0.7821 | 1.7308 | 2.3E-06 | TRUE | 4 |
| ENSG00000168003.19 | SLC3A2 | 4026.978 | 1.2469 | 0.5393 | 1.9544 | 0.002414 | TRUE | 4 |
| ENSG00000118515.12 | SGK1 | 306.564 | 1.2246 | 0.1558 | 2.2933 | 0.03717 | TRUE | 4 |
| ENSG00000197063.11 | MAFG | 539.765 | 1.2208 | 0.2179 | 2.2236 | 0.03003 | TRUE | 4 |
| ENSG00000115350.12 | POLE4 | 737.166 | 1.2205 | 0.3539 | 2.087 | 0.01545 | TRUE | 4 |
| ENSG00000221968.9 | FADS3 | 1179.264 | 1.2164 | 0.3203 | 2.1125 | 0.01892 | TRUE | 4 |
| ENSG00000144485.11 | HES6 | 685.184 | 1.2127 | 0.2471 | 2.1782 | 0.0266 | TRUE | 4 |
| ENSG00000116761.12 | CTH | 642.139 | 1.2086 | 0.6336 | 1.7837 | 0.000263 | TRUE | 4 |
| ENSG00000064666.15 | CNN2 | 285.797 | 1.1935 | 0.3826 | 2.0043 | 0.01124 | TRUE | 4 |
| ENSG00000243279.4 | PRAF2 | 106.443 | 1.1837 | 0.0797 | 2.2877 | 0.04736 | TRUE | 4 |
| ENSG00000125875.15 | TBC1D20 | 815.728 | 1.1814 | 0.1233 | 2.2396 | 0.0423 | TRUE | 4 |
| ENSG00000130222.11 | GADD45G | 592.413 | 1.1684 | 0.1288 | 2.208 | 0.04098 | TRUE | 4 |
| ENSG00000095951.18 | HIVEP1 | 206.984 | 1.134 | 0.1213 | 2.1468 | 0.0425 | TRUE | 4 |
| ENSG00000133639.6 | BTG1 | 1711.452 | 1.1221 | 0.4174 | 1.8268 | 0.006436 | TRUE | 4 |

| | | | | | | | | |
|---|---|---|---|---|---|---|---|---|
| ENSG00000196352.18 | CD55 | 707.951 | 1.1138 | 0.3362 | 1.8913 | 0.01457 | TRUE | 4 |
| ENSG00000168874.14 | ATOH8 | 237.076 | 1.1091 | 0.114 | 2.1041 | 0.04295 | TRUE | 4 |
| ENSG00000060138.13 | YBX3 | 358.496 | 1.1079 | 0.4872 | 1.7286 | 0.002231 | TRUE | 4 |
| ENSG00000114544.17 | SLC41A3 | 455.64 | 1.0933 | 0.1601 | 2.0265 | 0.03684 | TRUE | 4 |
| ENSG00000167996.16 | FTH1 | 3685.273 | 1.0809 | 0.4797 | 1.6821 | 0.002302 | TRUE | 4 |
| ENSG00000177426.22 | TGIF1 | 481.176 | 1.0746 | 0.1937 | 1.9555 | 0.03216 | TRUE | 4 |
| ENSG00000116679.17 | IVNS1ABP | 626.978 | 1.0568 | 0.2501 | 1.8635 | 0.02434 | TRUE | 4 |
| ENSG00000204386.13 | NEU1 | 2067.86 | 1.0246 | 0.2645 | 1.7848 | 0.02189 | TRUE | 4 |
| ENSG00000175003.15 | SLC22A1 | 4474.816 | -1.0425 | -1.6771 | -0.4078 | 0.004959 | TRUE | 4 |
| ENSG00000117594.10 | HSD11B1 | 1884.655 | -1.044 | -1.8721 | -0.2158 | 0.02829 | TRUE | 4 |
| ENSG00000172456.18 | FGGY | 774.518 | -1.0624 | -1.6881 | -0.4367 | 0.003622 | TRUE | 4 |
| ENSG00000164825.4 | DEFB1 | 610.028 | -1.0658 | -1.8294 | -0.3023 | 0.01701 | TRUE | 4 |
| ENSG00000187017.18 | ESPN | 585.169 | -1.0666 | -1.552 | -0.5813 | 0.000137 | TRUE | 4 |
| ENSG00000169047.6 | IRS1 | 231.043 | -1.1179 | -2.0746 | -0.1613 | 0.03581 | TRUE | 4 |
| ENSG00000196943.14 | NOP9 | 168.806 | -1.1182 | -2.0209 | -0.2155 | 0.02924 | TRUE | 4 |
| ENSG00000143257.13 | NR1I3 | 509.019 | -1.1693 | -1.8722 | -0.4663 | 0.004086 | TRUE | 4 |
| ENSG00000267467.4 | APOC4 | 616.52 | -1.2011 | -2.1308 | -0.2714 | 0.02352 | TRUE | 4 |
| ENSG00000003249.15 | DBNDD1 | 669.847 | -1.4417 | -2.5918 | -0.2916 | 0.02427 | TRUE | 4 |
| ENSG00000133027.18 | PEMT | 1236.432 | -1.5116 | -2.31 | -0.7132 | 0.000938 | TRUE | 4 |
| ENSG00000100100.14 | PIK3IP1 | 210.552 | -1.5675 | -3.1604 | 0.0253 | 0.04975 | TRUE | 4 |
| ENSG00000165841.11 | CYP2C19 | 273.419 | -1.6334 | -2.394 | -0.8728 | 0.000156 | TRUE | 4 |
| ENSG00000198650.11 | TAT | 3533.564 | -1.6885 | -3.1309 | -0.246 | 0.02897 | TRUE | 4 |

| | | | | | | | | |
|---|---|---:|---:|---:|---:|---:|:---:|---:|
| ENSG00000135447.17 | PPP1R1A | 383.304 | -1.8386 | -2.3597 | -1.3176 | 3.97E-10 | TRUE | 4 |
| ENSG00000140470.15 | ADAMTS17 | 117.693 | -2.0636 | -3.4365 | -0.6906 | 0.007059 | TRUE | 4 |
| ENSG00000140505.7 | CYP1A2 | 13655.33 | -2.1378 | -2.7095 | -1.566 | 2.19E-11 | TRUE | 4 |
| ENSG00000160602.14 | NEK8 | 41.471 | -6.4237 | -8.5518 | -4.2956 | 1.85E-07 | TRUE | 4 |

**Supplementary Table 2D_genes_sets**

| block | pathway | size | NES | padj | significant |
|---|---|---|---|---|---|
| Hallmark, pre-specified priority list | HALLMARK_XENOBIOTIC_METABOLISM | 189 | 0.89 | 0.903439 | FALSE |
| Hallmark, pre-specified priority list | HALLMARK_REACTIVE_OXYGEN_SPECIES_PATHWAY | 47 | 1.64 | 0.078531 | TRUE |
| Hallmark, pre-specified priority list | HALLMARK_P53_PATHWAY | 187 | 1.67 | 0.004148 | TRUE |
| Hallmark, pre-specified priority list | HALLMARK_UNFOLDED_PROTEIN_RESPONSE | 112 | 1.64 | 0.023673 | TRUE |
| Hallmark, pre-specified priority list | HALLMARK_APOPTOSIS | 140 | 1.51 | 0.100819 | FALSE |
| Hallmark, pre-specified priority list | HALLMARK_OXIDATIVE_PHOSPHORYLATION | 199 | 0.6 | 0.992109 | FALSE |
| Hallmark, pre-specified priority list | HALLMARK_BILE_ACID_METABOLISM | 104 | -1.85 | 0.023673 | TRUE |
| Hallmark, pre-specified priority list | HALLMARK_FATTY_ACID_METABOLISM | 146 | -1.54 | 0.076974 | TRUE |
| Hallmark, pre-specified priority list | HALLMARK_GLYCOLYSIS | 181 | 1.54 | 0.055524 | TRUE |
| Hallmark, pre-specified priority list | HALLMARK_TNFA_SIGNALING_VIA_NFKB | 179 | 1.8 | 1.95E-05 | TRUE |
| Hallmark, pre-specified priority list | HALLMARK_INFLAMMATORY_RESPONSE | 132 | 1.44 | 0.141632 | FALSE |
| Hallmark, pre-specified priority list | HALLMARK_COMPLEMENT | 165 | 1.14 | 0.731756 | FALSE |
| Hallmark, pre-specified priority list | HALLMARK_COAGULATION | 121 | 0.93 | 0.884596 | FALSE |

| | | | | | |
|---|---|---:|---:|---:|:---:|
| Hallmark, pre-specified priority list | HALLMARK_EPITHELIAL_MESENCHYMAL_TRANSITION | 145 | 1.72 | 0.004148 | TRUE |
| Hallmark, pre-specified priority list | HALLMARK_MYC_TARGETS_V1 | 199 | 1.31 | 0.3622 | FALSE |
| Hallmark, pre-specified priority list | HALLMARK_E2F_TARGETS | 190 | 1.55 | 0.040355 | TRUE |
| Hallmark, pre-specified priority list | HALLMARK_G2M_CHECKPOINT | 183 | 1.44 | 0.168603 | FALSE |
| Reactome, pre-specified subsets | REACTOME_KEAP1_NFE2L2_PATHWAY | 109 | 1.58 | 0.077069 | TRUE |
| Reactome, pre-specified subsets | REACTOME_PERK_REGULATES_GENE_EXPRESSION | 32 | 1.62 | 0.126816 | FALSE |
| Reactome, pre-specified subsets | REACTOME_ATF4_ACTIVATES_GENES_IN_RESPONSE_TO_ENDOPLASMIC_RETICULUM_STRESS | 27 | 1.62 | 0.113886 | FALSE |
| Reactome, pre-specified subsets | REACTOME_PHASE_I_FUNCTIONALIZATION_OF_COMPOUNDS | 90 | -1.75 | 0.079093 | TRUE |
| Reactome, pre-specified subsets | REACTOME_PHASE_II_CONJUGATION_OF_COMPOUNDS | 91 | 0.78 | 0.945063 | FALSE |
| Reactome, pre-specified subsets | REACTOME_BILE_ACID_AND_BILE_SALT_METABOLISM | 41 | -1 | 0.814696 | FALSE |
| Reactome, pre-specified subsets | REACTOME_RESPIRATORY_ELECTRON_TRANSPORT | 155 | -1.06 | 0.700387 | FALSE |
| Reactome, pre-specified subsets | REACTOME_INTRINSIC_PATHWAY_FOR_APOPTOSIS | 52 | 1.23 | 0.681107 | FALSE |

**Supplementary Table 2E_genes sets_significant**

| pathway | collection | size | NES | padj | leadingEdge |
| --- | --- | --- | --- | --- | --- |
| HALLMARK_TNFA_SIGNALING_VIA_NFKB | Hallmark | 179 | 1.796276 | 1.95E-05 | GFPT2;HBEGF;KLF4;TNFSF9;DUSP5;CD44;ATF3;RNF19B;SERPINE1;GADD45B;IER5;PPP1R15A;IRS2;BTG3;IER2;SGK1;BTG1;TGIF1;SNN;NFIL3;CCN1;PHLDA1;GADD45A;TIPARP;BCL6;CDKN1A;SAT1;MAFF;DUSP1;EIF1;MYC;JUN;TRIB1;JUNB;YRDC;NFE2L2;EHD1;ZFP36;PHLDA2;SQSTM1;IL18;DNAJB4;PNRC1;RCAN1;PLK2;SPSB1 |
| REACTOME_AMINO_ACID_TRANSPORT_ACROSS_THE_PLASMA_MEMBRANE | Reactome | 27 | 1.744649 | 0.023673 | SLC7A11;SLC6A6;SLC1A4;SLC38A1;SLC3A2;SLC7A1;SLC38A2;SLC7A5 |
| HALLMARK_EPITHELIAL_MESENCHYMAL_TRANSITION | Hallmark | 145 | 1.724429 | 0.004148 | APLP1;IGFBP3;QSOX1;CD44;TAGLN;MSX1;SERPINE1;GADD45B;FZD8;SERPINE2;FGF2;PFN2;CCN2;ITGA2;TNFRSF11B;TIMP3;CCN1;GADD45A;SAT1;JUN;EMP3 |
| REACTOME_CLASS_B_2_SECRETIN_FAMILY_RECEPTORS | Reactome | 46 | 1.712502 | 0.026304 | CALCA;CALCB;ADM;FZD8;CD55;FZD6;GNB2 |
| REACTOME_HSF1_DEPENDENT_TRANSACTIVATION | Reactome | 32 | 1.694126 | 0.065537 | HSPA6;HSPA1B;HSPA1A;DNAJB1;CRYAB;HSPA2;HSPH1;HSPB8;HSP90AA1;HSPA8;FKBP4;HSP90AB1;TNFRSF21;HSF1;PTGES3;MRPL18;DNAJB6 |
| REACTOME_REGULATION_OF_HSF1_MEDIATED_HEAT_SHOCK_RESPONSE | Reactome | 77 | 1.692089 | 0.021011 | HSPA6;HSPA1B;HSPA1A;DNAJB1;HSPA13;HSPA2;BAG3;HSPH1;HSPA4L;SIRT1;HSPA5;CCAR2;HSPA8;BAG2;BAG1;FKBP4;MAPK1;HSPA4;TNFRSF21;HSF1 |

| | | | | | |
|---|---|---|---|---|---|
| REACTOME_IMMUNOREGULATORY_INTERACTIONS_BETWEEN_A_LYMPHOID_AND_A_NON_LYMPHOID_CELL | Reactome | 48 | 1.687416 | 0.067272 | ULBP1;MICA |
| REACTOME_ATTENUATION_PHASE | Reactome | 23 | 1.685496 | 0.067256 | HSPA6;HSPA1B;HSPA1A;DNAJB1;HSPA2;HSPH1;HSP90AA1;HSPA8;FKBP4;HSP90AB1;TNFRSF21;HSF1;PTGES3;MRPL18;DNAJB6 |
| REACTOME_RESPONSE_OF_EIF2AK1_HRI_TO_HEME_DEFICIENCY | Reactome | 15 | 1.675943 | 0.076911 | ASNS;CHAC1;DDIT3;ATF3;PPP1R15A;TRIB3;EIF2S2;ATF4;ATF5;EIF2S1 |
| HALLMARK_MTORC1_SIGNALING | Hallmark | 192 | 1.673393 | 0.004148 | NIBAN1;MTHFD2;ASNS;G6PD;DDIT3;PHGDH;SLC7A11;DDIT4;SLC6A6;SLC1A4;PPP1R15A;PSAT1;TXNRD1;CTH;MCM4;TRIB3;NFIL3;IFRD1;HPRT1;PNP;CDKN1A;LGMN;GMPS;GCLC;HSPA5;GSR;RRP9;GLA;STIP1;EIF2S2;NFKBIB;ALDOA;ACSL3;HSPD1;SLC7A5;PLOD2;CACYBP;HSPA4;WARS1;GBE1;CCT6A;GLRX;SQSTM1;TCEA1;ETF1;TES;IMMT |

| | | | | | |
|---|---|---|---|---|---|
| HALLMARK_HYPOXIA | Hallmark | 173 | 1.672483 | 0.004148 | IGFBP3;HMOX1;ADM;STC2;DDIT3;DDIT4;ATF3;SLC6A6;SERPINE1;PPP1R15A;IRS2;NDRG1;CCN2;BTG1;NFIL3;CCN1;SIAH2;JMJD6;P4HA2;TIPARP;MT2A;CDKN1A;PLIN2;HSPA5;MAFF;DUSP1;MT1E;JUN;PIM1;ANGPTL4;ALDOA;ANKZF1;GBE1;ZFP36;GLRX;PAM;FOXO3;TES;PNRC1;TGFBI;AKAP12;KDM3A;HDLBP |
| REACTOME_NGF_STIMULATED_TRANSCRIPTION | Reactome | 35 | 1.672413 | 0.055524 | RRAD;ID1;ID3;SGK1;SRF;JUND;TRIB1;JUNB;CREB1 |
| REACTOME_RESPONSE_OF_EIF2AK4_GCN2_TO_AMINO_ACID_DEFICIENCY | Reactome | 98 | 1.671488 | 0.027151 | ASNS;DDIT3;ATF3;TRIB3;RPS2;RPS12;EIF2S2;RPL36;ATF4;RPS28;EIF2S1;RPL26;RPL31;RPL12;RPL37A;RPS21;RPS18;RPL15;RPLP0;RPS27;RPS15;RPLP1;RPS20;RPS16;RPL32;RPL28;RPL13;RPS25;RPL22;RPS3;RPS24;RPL37;RPS13;RPS3A;RPL8;RPS10;RPS29;RPL23;RPL18A;RPS5;UBA52;RPL35A;RPL18;CEBPB;RPL35;RPL41;RPL7A;RPL17;RPS15A;RPL6;RPL9;RPL23A;RPL39L;RPL38;RPS23;RPL5;RPL27;FAU;RPS17;RPL14;RPL10;RPS8;EIF2S3;RPS14;RPLP2;RPL34;RPL39;RPL24;RPL7;RPL11;RPS4X;RPS26 |

| | | | | | |
|---|---|---|---|---|---|
| HALLMARK_P53_PATHWAY | Hallmark | 187 | 1.67093 | 0.004148 | HBEGF;HMOX1;KLF4;TNFSF9;DDIT3;SLC7A11;DDIT4;RRAD;ATF3;MKNK2;LDHB;CDKN2B;RNF19B;PLK3;CSRNP2;IER5;PPP1R15A;UPP1;NDRG1;SLC3A2;BTG1;TSPYL2;TRIB3;H1-2;GADD45A;PCNA;HSPA4L;TRAF4;CDKN1A;SAT1;DNTTIP2;JUN;HRAS;RPS12;TRAFD1;RPL36;CDKN2AIP;BAK1;PITPNC1;FOXO3;BAX;CCND3;PLK2;RACK1;TPD52L1;ISCU;FBXW7;IER3;CEBPA |
| REACTOME_HSF1_ACTIVATION | Reactome | 26 | 1.661918 | 0.088757 | HSPA6;HSPA1B;HSPA1A;DNAJB1;HSPH1;HSP90AA1;FKBP4;HSP90AB1;TNFRSF21;HSF1;PTGES3;MRPL18;DNAJB6 |
| REACTOME_CELLULAR_RESPONSE_TO_HEAT_STRESS | Reactome | 95 | 1.654436 | 0.023673 | HSPA6;HSPA1B;HSPA1A;DNAJB1;CRYAB;HSPA13;HSPA2;BAG3;HSPH1;HSPB8;HSP90AA1;HSPA4L;SIRT1;HSPA5;CCAR2;HSPA8;BAG2;BAG1;FKBP4;HSP90AB1;MAPK1;HSPA4;TNFRSF21;HSF1 |
| HALLMARK_UNFOLDED_PROTEIN_RESPONSE | Hallmark | 112 | 1.642309 | 0.023673 | MTHFD2;ASNS;CHAC1;STC2;DDIT4;ATF3;SLC1A4;H2AX;PSAT1;TSPYL2;BAG3;ERN1;EIF4A3;EIF4EBP1;HERPUD1;NOP56;HSPA5;WIPI1;RRP9;NPM1;ATF4;EEF2;DNAJB9;SLC7A5;EIF2S1 |
| HALLMARK_REACTIVE_OXYGEN_SPECIES_PATHWAY | Hallmark | 47 | 1.63791 | 0.078531 | MPO;G6PD;CDKN2D;SRXN1;ABCC1;GCLM;TXNRD1;PRNP;GCLC;FTL;GSR;JUNB |

| | | | | | |
| --- | --- | --- | --- | --- | --- |
| REACTOME_SENESCENCE_ASSOCIATED_SECRETORY_PHENOTYPE_SASP | Reactome | 83 | 1.634685 | 0.055524 | CDKN2D;H4C8;CDKN2B;H2BC21;H2AX;CDKN1A;H2BC5;H2AC6;JUN;UBE2D1;RPS6KA2;MAPK7;UBC;CDK2;H2BC4;MAPK1;UBE2S;ANAPC16;H2BC12;ANAPC5;H3-3A;UBA52;ANAPC11;CEBPB |
| REACTOME_AMYLOID_FIBER_FORMATION | Reactome | 79 | 1.634445 | 0.074487 | CALCA;TSPAN5;H4C8;H2BC21;H2AX;SIAH2;H2AZ1;H2BC5;H2AC6;UBC;H2BC4;TGFBI;TSPAN14;H2BC12;MFGE8;H3-3A;UBA52;GGA3 |
| HALLMARK_KRAS_SIGNALING_UP | Hallmark | 147 | 1.628481 | 0.021011 | GFPT2;MMP10;IGFBP3;HBEGF;KLF4;IRF8;SCN1B;PCSK1N;PPP1R15A;ETV5;ITGA2;GADD45G;BTBD3;TSPAN7;MAFB;CPE;TRIB1;DUSP6;YRDC;ANGPTL4;USP12 |
| REACTOME_NUCLEAR_EVENTS_KINASE_AND_TRANSCRIPTION_FACTOR_ACTIVATION | Reactome | 55 | 1.613053 | 0.078531 | RRAD;ID1;ID3;SGK1;SRF;JUND;MEF2A;TRIB1;DUSP6;JUNB;RPS6KA2;MAPK7;MAPK1;CREB1;PPP2R1B;PPP2CB |
| HALLMARK_UV_RESPONSE_UP | Hallmark | 143 | 1.610612 | 0.047715 | ASNS;HMOX1;RRAD;ATF3;PDLIM3;CDKN2B;MSX1;DNAJB1;CHKA;HSPA13;BTG3;H2AX;HSPA2;GLS;BCL2L11;BTG1;PPAT;NXF1;AMD1;CASP3;STIP1;JUNB;STARD3;AQP3;BSG;FKBP4;ALDOA;DNAJA1;CDC34;PPT1;CDK2;BAK1;PRKCD;SQSTM1;SLC25A4;PPP1R2;CCND3 |
| REACTOME_DNA_DAMAGE_TELOMERE_STRESS_INDUCED_SENESCENCE | Reactome | 58 | 1.609108 | 0.081351 | H4C8;H2BC21;H2AX;HMGA1;H1-2;CDKN1A;H2BC5;H2AC6;H1-0;ASF1A;CDK2;H2BC4 |

| | | | | | |
|---|---|---|---|---|---|
| REACTOME_EUKARYOTIC_TRANSLATION_ELONGATION | Reactome | 89 | 1.597226 | 0.065537 | RPS2;RPS12;RPL36;RPS28;EEF2;RPL26;RPL31;RPL12;RPL37A;RPS21;RPS18;RPL15;RPLP0;RPS27;RPS15;RPLP1;RPS20;RPS16;RPL32;RPL28;RPL13;RPS25;RPL22;RPS3;RPS24;RPL37;RPS13;RPS3A;RPL8;RPS10;RPS29;RPL23;RPL18A;EEF1A1;RPS5;UBA52;RPL35A;RPL18;RPL35;RPL41;RPL7A;RPL17;RPS15A;RPL6;RPL9;EEF1D;RPL23A;RPL39L;RPL38;RPS23;RPL5;RPL27;FAU;RPS17;RPL14;RPL10;RPS8;RPS14;RPLP2;RPL34;RPL39;RPL24;RPL7;RPL11;RPS4X;RPS26;RPL21;RPSA;RPS11;RPL10A;RPS9;RPS6 |

| | | | | | |
|---|---|---|---|---|---|
| REACTOME_NONSENSE_MEDIATED_DECAY_NMD | Reactome | 112 | 1.594733 | 0.053509 | EIF4A3;RPS2;RPS12;RPL36;RPS28;RPL26;RPL31;RPL12;RPL37A;RPS21;RPS18;RPL15;RPLP0;ETF1;RPS27;RPS15;RPLP1;RPS20;RPS16;RPL32;PABPC1;RPL28;RPL13;RPS25;RPL22;RPS3;UPF3B;RPS24;RPL37;RPS13;RPS3A;RPL8;RPS10;SMG5;RPS29;RPL23;RPL18A;MAGOH;RPS5;UBA52;RPL35A;RPL18;RPL35;RPL41;RPL7A;RPL17;RPS15A;RPL6;RPL9;RPL23A;RPL39L;RPL38;RPS23;RPL5;RPL27;FAU;PNRC2;RPS17;RPL14;RPL10;RNPS1;RPS8;UPF1;RPS14;RPLP2;SMG1;NCBP2;RPL34;RPL39;RPL24;RPL7;RPL11;RPS4X;RPS26;RPL21;RPSA;RPS11;RPL10A;RPS9;GSPT1;RPS6 |
| REACTOME_NCAM_SIGNALING_FOR_NEURITE_OUT_GROWTH | Reactome | 42 | 1.592964 | 0.091566 | FGFR1;PRNP;HRAS;SOS1;MAPK1;CREB1 |
| REACTOME_NUCLEAR_EVENTS_MEDIATED_BY_NFE2L2 | Reactome | 83 | 1.586306 | 0.076974 | G6PD;HMOX1;SLC7A11;SRXN1;ABCC1;GCLM;TXNRD1;MAFG;GCLC;GSR;MYC;PGD;ATF4;NFE2L2;UBC;TKT;SQSTM1 |

| | | | | | |
|---|---|---|---|---|---|
| REACTOME_EUKARYOTIC_TRANSLATION_INITIATION | Reactome | 115 | 1.58448 | 0.055524 | EIF4EBP1;RPS2;RPS12;EIF2B2;EIF2S2;EIF3D;RPL36;RPS28;EIF2S1;RPL26;RPL31;RPL12;RPL37A;RPS21;RPS18;RPL15;RPLP0;RPS27;RPS15;RPLP1;RPS20;RPS16;EIF4A2;RPL32;PABPC1;RPL28;RPL13;RPS25;RPL22;RPS3;EIF4H;EIF3H;RPS24;RPL37;RPS13;RPS3A;RPL8;RPS10;RPS29;RPL23;RPL18A;EIF5B;RPS5;EIF5;UBA52;RPL35A;RPL18;RPL35;RPL41;RPL7A;RPL17;RPS15A;RPL6;EIF3A;RPL9;RPL23A;RPL39L;RPL38;RPS23;RPL5;RPL27;FAU;RPS17;RPL14;RPL10;EIF3J;RPS8;EIF2S3;EIF4E;RPS14;RPLP2;RPL34;RPL39;RPL24;RPL7;RPL11;RPS4X;RPS26;RPL21;EIF4B;RPSA;RPS11;RPL10A;EIF2B4;RPS9;RPS6;EIF2B3;EIF3F |
| REACTOME_G_ALPHA_S_SIGNALLING_EVENTS | Reactome | 74 | 1.581645 | 0.081351 | CALCA;CALCB;ADM;GRK6;GNB2 |
| REACTOME_KEAP1_NFE2L2_PATHWAY | Reactome | 109 | 1.579331 | 0.077069 | G6PD;HMOX1;SLC7A11;SRXN1;ABCC1;SESN2;GCLM;TXNRD1;MAFG;MAP1LC3B;CDKN1A;GCLC;GSR;MYC;PGD;ATF4;NFE2L2;UBC;TKT;PRKCD;SQSTM1;TXN;PSMC6;EIF2AK3;PRKCI;CSNK2A1 |

| | | | | | |
| --- | --- | --- | --- | --- | --- |
| REACTOME_OXIDATIVE_STRESS_INDUCED_SENESCENCE | Reactome | 96 | 1.56377 | 0.076911 | CBX4;CDKN2D;H4C8;CDKN2B;H2BC21;H2AX;MAP4K4;H2BC5;H2AC6;JUN;UBC;H2BC4;MAPK1;PHC2;MAP2K4;MAP2K3;TXN;H2BC12;H3-3A;UBA52;MAPK9;AGO3;RBBP4;UBB;SCMH1 |
| REACTOME_SRP_DEPENDENT_COTRANSLATIONAL_PROTEIN_TARGETING_TO_MEMBRANE | Reactome | 109 | 1.563684 | 0.081351 | RPS2;RPS12;RPL36;RPS28;RPL26;RPL31;SSR3;RPL12;RPL37A;RPS21;RPS18;RPL15;RPLP0;RPS27;RPS15;RPLP1;SSR4;RPS20;RPS16;RPL32;RPL28;RPL13;RPS25;RPL22;RPS3;RPS24;RPL37;RPS13;RPS3A;SRP68;RPL8;SRP72;RPS10;RPS29;RPL23;RPL18A;RPS5;UBA52;RPL35A;RPL18;RPL35;RPL41;RPL7A;RPL17;RPS15A;RPL6;RPL9;RPL23A;RPL39L;RPL38;RPS23;RPL5;RPL27;FAU;RPS17;RPN2;RPL14;RPL10;RPS8;SEC61A1;RPS14;RPLP2;RPL34;RPL39;SRPRB;RPL24;RPL7;RPL11;RPS4X;RPS26;SEC61G;RPL21;RPSA;RPS11;RPL10A;RPS9;RPS6;SSR2;DDOST |

| | | | | | |
|---|---|---|---|---|---|
| REACTOME_CELLULAR_RESPONSE_TO_STARVATION | Reactome | 149 | 1.548298 | 0.067272 | ASNS;DDIT3;ATF3;SESN2;ATP6V1C2;TRIB3;RPS2;RPS12;EIF2S2;RPL36;ATF4;RPS28;EIF2S1;RPL26;RPL31;RPL12;RPL37A;RPS21;RPS18;RPL15;RHEB;ATP6V0B;RPLP0;RPS27;RPS15;RPLP1;NPRL2;RPS20;RPS16;RPL32;RPL28;RPL13;RPS25;RPL22;RPS3;RPS24;RPL37;RPS13;RPS3A;RPL8;FLCN;ATP6V1C1;RPS10;RPS29;RPL23;RPL18A;RPS5;UBA52;RPL35A;RPL18;CEBPB;ATP6V1H;RPL35;RPL41;RPL7A;RPL17;RPS15A;RPL6;RPL9;RPL23A;ATP6V1F;RPL39L;RPL38;ATP6V1E1;RPS23;RPL5;RPL27;FAU;RPS17;RPL14;RPL10;RPS8;EIF2S3;LAMTOR4;RPS14;RPLP2;LAMTOR3;RPL34;RPL39;RPL24;RPL7;RPL11;RPS4X;RPS26 |
| HALLMARK_E2F_TARGETS | Hallmark | 190 | 1.546256 | 0.040355 | MTHFD2;PTTG1;STMN1;HMGB2;CDKN3;H2AX;HMGA1;POLE4;MCM4;CKS2;H2AZ1;TRA2B;PCNA;CDKN1A;NOP56;MYC;MCM3;ASF1A;EIF2S1;CBX5;JPT1;UBE2S;KPNA2;SSRP1;CKS1B;UBE2T;IPO7;SLBP;HUS1 |

| | | | | | |
|---|---|---|---|---|---|
| REACTOME_CELLULAR_SENESCENCE | Reactome | 161 | 1.53764 | 0.071143 | CBX4;CDKN2D;H4C8;ID1;CDKN2B;H2BC21;H2AX;HMGA1;H1-2;MAP4K4;CDKN1A;H2BC5;H2AC6;H1-0;JUN;UBE2D1;RPS6KA2;MAPK7;UBC;ASF1A;CDK2;H2BC4;MAPK1;PHC2;MAP2K4;UBE2S;ANAPC16;MAP2K3;TXN;H2BC12;ANAPC5;H3-3A;UBA52;ANAPC11;MAPK9;CEBPB;AGO3;RBBP4;UBB;SCMH1 |
| HALLMARK_GLYCOLYSIS | Hallmark | 181 | 1.535903 | 0.055524 | IGFBP3;QSOX1;CHST1;G6PD;CD44;STC2;DDIT4;STMN1;PKM;IRS2;MERTK;CTH;B3GAT3;P4HA2;PYGB;GCLC;HSPA5;RBCK1;RARS1;FKBP4;ANGPTL4;ALDOA;B4GALT4;CHPF;PLOD2;B4GALT7;ANKZF1;GLRX;PAM;GNPDA1;TGFBI;HDLBP;TXN;IER3;MET;PPP2CB;NDUFV3;SRD5A3;COPB2;TPI1;POLR3K;PLOD1;ME2;HAX1 |
| REACTOME_GPCR_LIGAND_BINDING | Reactome | 171 | 1.534978 | 0.071143 | CALCA;CALCB;ADM;FZD8;CD55;FZD6;NMB;GNB2;AGTR1 |
| HALLMARK_MYOGENESIS | Hallmark | 138 | 1.530368 | 0.078531 | IGFBP3;HBEGF;STC2;TAGLN;GADD45B;CRYAB;FGF2;IFRD1;HSPB8;CKB;CDKN1A;PRNP;PDLIM7;MEF2A;BAG1;ATP6AP1 |

| | | | | | |
|---|---|---|---|---|---|
| REACTOME_INFLUENZA_INFECTION | Reactome | 152 | 1.516934 | 0.076974 | HSPA1A;HSP90AA1;RPS2;RPS12;RPL36;RPS28;POLR2G;RPL26;RPL31;RPL12;RPL37A;RPS21;RPS18;RPL15;RPLP0;RPS27;RPS15;RPLP1;KPNA2;RPS20;RPS16;RPL32;RPL28;RPL13;RPS25;RPL22;RPS3;POLR2A;RPS24;RPL37;RPS13;RPS3A;RPL8;RPS10;RPS29;RPL23;RPL18A;POLR2L;RPS5;NUP58;UBA52;RPL35A;GTF2F1;RPL18;RPL35;RPL41;RPL7A;RPL17;RPS15A;RPL6;POLR2B;NUP88;RPL9;RPL23A;RPL39L;RPL38;RPS23;KPNA4;RPL5;RPL27;FAU;RPS17;NUP153;RPL14;RPL10;CALR;NUP214;RPS8;NUP210;RPS14;RPLP2;RPL34;RPL39;RPL24;RPL7;RPL11;RPS4X;RPS26;NUP160;TGFB1;POLR2H;RPL21;POLR2E;NUP107;RPSA;SEH1L;RPS11;RPL10A;RPS9;RPS6 |
| HALLMARK_ESTROGEN_RESPONSE_LATE | Hallmark | 170 | 1.501055 | 0.074487 | CHST8;KLF4;CD44;PDLIM3;SLC1A4;BTG3;EEIG1;ATP2B4;SGK1;ARL3;SIAH2;HSPB8;HSPA4L;HPRT1;SLC16A1;CPE;CKB;CYP4F11;GLA;NXT1;ALDH3A2;BAG1;METTL3;FKBP4;RPS6KA2;UNC13B;SLC7A5;ZFP36;JAK1;TPD52L1;TSPAN13;AFF1;WFS1 |

| | | | | | |
|---|---|---|---|---|---|
| HALLMARK_ESTROGEN_RESPONSE_EARLY | Hallmark | 175 | 1.47034 | 0.085121 | PODXL;KLF4;CD44;STC2;SH3BP5;PDLIM3;SLC1A4;ENDOD1;EEIG1;ARL3;SIAH2;HSPB8;TIPARP;SLC16A1;FHL2;DLC1;GLA;MYC;NXT1;BAG1;AQP3;FKBP4;RPS6KA2;SLC7A5;UGCG;MINDY1;TPD52L1;AFF1;WFS1;SLC39A6;SLC22A5;NHERF1;NBL1 |
| REACTOME_ESR_MEDIATED_SIGNALING | Reactome | 175 | 1.455057 | 0.098677 | HBEGF;RUNX1;H4C8;TLE3;H2BC21;H2AX;SRF;JUND;CHD1;HSP90AA1;GTF2A1;H2BC5;H2AC6;CALM1;GNB2;MYC;JUN;HRAS;FKBP4;EBAG9;POLR2G;HSP90AB1;H2BC4;MAPK1;CREB1;FOXO3;KPNA2;PTGES3;POLR2A;H2BC12;POLR2L;GNB5;NCOA1;H3-3A;GTF2F1;AGO2;POLR2B;GNG10;AGO3 |

| | | | | | |
| --- | --- | --- | --- | --- | --- |
| REACTOME_CELLULAR_RESPONSES_TO_STIMULI | Reactome | 818 | 1.440018 | 3.41E-05 | [illegible]1B;G6PD;HMOX1;ADM;CBX4;CDKN2D;MT1A;H4C8;HSPA1A;DDIT3;SLC7A11;SRXN1;ATF3;ID1;ABCC1;CDKN2B;SESN2;DNAJB1;CRYAB;PPP1R15A;ATP6V1C2;HSPA13;GCLM;H2BC21;H2AX;HSPA2;HMGA1;TXNRD1;MAFG;TSPYL2;TRIB3;BAG3;HSPH1;ERN1;MT1X;H1-2;MAP1LC3B;HSPB8;ELOC;MT2A;HSP90AA1;HSPA4L;SIRT1;HERPUD1;MAP4K4;CDKN1A;H2BC5;VCL;GCLC;HSPA5;CCAR2;WIPI1;MT1G;GSK3A;H2AC6;HSPA8;CALM1;GSR;GNB2;BAG2;MT1E;MYC;H1-0;JUN;RPS2;BAG1;RPS12;STIP1;EIF2S2;UBE2D1;RPL36;SIN3A;FKBP4;RPS6KA2;PGD;ATF4;HM13;RPS28;ATF5;DNAJA1;NFE2L2;DNAJB9;MAPK7;HSPD1;HSP90AB1;UBC;ASF1A;CDK2;H2BC4;EIF2S1;TKT;MAPK1;HS |
| REACTOME_SIGNALING_BY_GPCR | Reactome | 351 | 1.38717 | 0.081351 | CALCA;HBEGF;CALCB;ARHGEF3;ADM;RGS2;FZD8;DGKE;GRK6;CD55;ARHGEF9;FZD6;NMB;DGKZ;CALM1;GNB2;AGTR1;HRAS;SOS1;DGKQ;RPS6KA2;MAPK7;GNA13;MAPK1;CREB1;PSAP;PRKCD;FZD4;KPNA2 |

| | | | | | |
|---|---|---|---|---|---|
| HALLMARK_FATTY_ACID_METABOLISM | Hallmark | 146 | -1.53723 | 0.076974 | AQP7;ACADL;REEP6;ACAA2;CYP1A1;ACOX1;NTHL1;HMGCS2;CPT2;ECH1;LGALS1;ACAT2;NSDHL;ECHS1;HSD17B4;ACADVL;CRYZ;HSD17B11;HPGD;ALAD;SUCLG2;EHHADH;ACOT2;ECI2;HADH;HSD17B7;MIX23;HMGCL;BPHL;ADH1C;HSD17B10;RETSAT;DECR1;FASN;ACADS;GCDH;VNN1;MAOA;SUCLG1;YWHAH;ALDH9A1;ACOT8;GRHPR;SDHA;D2HGDH;MGLL;HMGCS1;ETFDH;IDI1;PDHA1;IDH3G;TDO2;G0S2;HIBCH;MLYCD;FABP1;EPHX1;HSDL2;MDH2;ACADM;RDH11;UROD;GSTZ1;UBE2L6;ENO3;ACSM3;DHCR24;IDH3B;SDHD;DLD;ACAA1;S100A10;SERINC1;CYP4A22;PCBD1;ELOVL5;ALDH1A1;BCKDHB |
| REACTOME_FATTY_ACID_METABOLISM | Reactome | 150 | -1.55049 | 0.085121 | CYP1A2;CYP2C19;GGT1;RXRA;CYP4F2;ACOX3;FADS2;SLC27A3;ACADL;CYP2J2;CYP2C8;ACAA2;CYP1A1;ACOX1;PON1;ACOT1;PCCB;CPT2;ACBD5;DBI;ECHS1;HSD17B4;ACADVL;HPGD;CYP2C9;EHHADH;ACOT2;ECI2;SCP2;HADH;PCCA;ACOT12;DECR1;PON2;ACOT9;PRKAG2;FASN;ACADS;GPX1;ACOT8;EPHX2;ACAD11;NDUFAB1;PON3;ACOX2;NUDT7;ACBD4;CROT;ELOVL2;GPX2 |

| | | | | | |
|---|---|---|---|---|---|
| REACTOME_COMPLEMENT_CASCADE | Reactome | 47 | -1.67272 | 0.078531 | MASP2;SERPING1;CFHR2;CPN2;VTN;CPB2;F2;C8G;PROS1;C1S;CFHR1;C5;C2;C4BPB;CFH;C9;C3;C4BPA;MASP1;C1R;CFI;CD46;CFB;C8B |
| REACTOME_PHASE_I_FUNCTIONALIZATION_OF_COMPOUNDS | Reactome | 90 | -1.74861 | 0.079093 | CYP1A2;CYP2C19;RXRA;CYP4F2;CYP27A1;MAOB;CYP2J2;CYP2C8;CYP1A1;CES2;FDX1;CYP3A4;ALDH2;AADAC;CYP4F12;CYP3A7;CYP3A5;CYP2C9;NCOA2;CYP2B6;BPHL;ADH1C;CYP2C18;CYP2D6;CYP51A1;MAOA;ADH1B;MTARC2;CMBL |
| REACTOME_CYTOCHROME_P450_ARRANGED_BY_SUBSTRATE_TYPE | Reactome | 52 | -1.79134 | 0.046271 | CYP1A2;CYP2C19;RXRA;CYP4F2;CYP27A1;CYP2J2;CYP2C8;CYP1A1;FDX1;CYP3A4;CYP4F12;CYP3A7;CYP3A5;CYP2C9;NCOA2;CYP2B6;CYP2C18;CYP2D6;CYP51A1 |
| REACTOME_FORMATION_OF_THE_CORNIFIED_ENVELOPE | Reactome | 27 | -1.79288 | 0.074487 | DSC2;JUP;PKP2;DSP;PERP;CAPNS1;KRT8;PRSS8;KRT18;PCSK6;DSG2 |
| REACTOME_ACTIVATION_OF_GENE_EXPRESSION_BY_SREBF_SREBP | Reactome | 42 | -1.81613 | 0.074487 | RXRA;MVD;SREBF2;MVK;DHCR7;LSS;TBL1XR1;FDPS;NCOA2;FASN;CYP51A1;HMGCS1;IDI1 |
| REACTOME_REGULATION_OF_CHOLESTEROL_BIOSYNTHESIS_BY_SREBP_SREBF | Reactome | 55 | -1.85193 | 0.093525 | RXRA;MVD;INSIG1;SREBF2;MVK;DHCR7;LSS;SEC24A;TBL1XR1;FDPS;NCOA2;FASN;CYP51A1;MBTPS1;HMGCS1;IDI1;SAR1B;SC5D;SEC23A;HMGCR;ACACB;SCD |

| | | | | | |
|---|---|---|---|---|---|
| HALLMARK_BILE_ACID_METABOLISM | Hallmark | 104 | -1.85214 | 0.023673 | NR1I2;GNMT;RXRA;CYP27A1;ALDH8A1;SERPINA6;AR;FADS2;ABCA6;CAT;PEX6;APOA1;PXMP2;HSD3B7;HSD17B4;ABCA5;SLC22A18;PIPOX;HAO1;HSD17B11;PEX7;SCP2;RETSAT;LONP2;SLC27A5;SLC29A1;AGXT;GSTK1;ALDH9A1;HSD17B6;EPHX2;ABCA9;IDI1;PEX13;ISOC1;IDH2;CROT;PEX19 |
| REACTOME_DISEASES_OF_HEMOSTASIS | Reactome | 16 | -1.87976 | 0.078474 | F12;SERPING1;F2;F11;TPST2;GGCX;KLKB1 |
| REACTOME_GLYOXYLATE_METABOLISM_AND_GLYCINE_DEGRADATION | Reactome | 19 | -1.90974 | 0.076489 | GNMT;PXMP2;GOT2;HAO1;DAO;KGD4;ALDH4A1;AGXT;GRHPR;HOGA1;GCSH;DLD;OGDH |
| REACTOME_MITOCHONDRIAL_FATTY_ACID_BETA_OXIDATION | Reactome | 35 | -1.93726 | 0.055524 | ACADL;ACAA2;ACOT1;PCCB;DBI;ECHS1;ACADVL;ACOT2;HADH;PCCA;ACOT12;DECR1;ACOT9;ACADS;ACAD11;NDUFAB1;ACADM;THEM4;MMUT;ACSM3 |
| REACTOME_CHOLESTEROL_BIOSYNTHESIS | Reactome | 26 | -1.96903 | 0.078531 | MVD;EBP;SREBF2;MVK;MSMO1;ACAT2;NSDHL;DHCR7;LSS;FDPS;HSD17B7;CYP51A1;HMGCS1;IDI1;SC5D;DHCR24;HMGCR |
| REACTOME_PLASMA_LIPOPROTEIN_ASSEMBLY | Reactome | 18 | -1.97383 | 0.027869 | APOC4;APOA1;APOC3;APOC2;MTTP;APOC1;APOB;APOE;APOA2;APOA4 |
| REACTOME_O_GLYCOSYLATION_OF_TSR_DOMAIN_CONTAINING_PROTEINS | Reactome | 21 | -2.01608 | 0.05079 | ADAMTS17;ADAMTSL3 |

| | | | | | |
|---|---|---|---|---|---|
| REACTOME_XENOBIOTICS | Reactome | 20 | -2.1197 | 0.023673 | CYP1A2;CYP2C19;CYP2J2;CYP2C8;CYP1A1;CYP3A4;CYP3A7;CYP3A5;CYP2C9;CYP2B6;CYP2C18;CYP2D6 |
